# Breaking the frame-rate limit of calcium imaging

**DOI:** 10.64898/2026.12.12.773576

**Authors:** Ryoma Hattori

## Abstract

Calcium imaging has transformed neuroscience, yet one limit has survived every generation of sensor. A scanning microscope samples each neuron once per frame, and imaging more neurons drives frame rates down to a few hertz, far slower than neurons spike. Experiments have traded the number of neurons recorded against knowing when they fired. A neural network trained to place spikes within the frame infers spike timing as accurately as existing methods from imaging at five to ten times the frame rate. It outperforms existing methods on correlation, spike detection and spike timing across indicators, frame rates and noise, and recovers the shape, variability and single-trial timing of sensory responses that existing methods distort at low frame rates, where it is the only method that describes these responses better than the fluorescence itself. It runs hundreds of times faster than other methods that return spike times and generalizes to indicators and cell types without training ground truth, bringing spike timing to large-scale calcium imaging.

---

Neural computation unfolds on the timescale of single spikes. Sensory responses begin within tens of milliseconds of a stimulus^1,2^, neurons that fire within a few milliseconds of one another drive their targets far more effectively than those that do not^3^, synapses change according to millisecond differences in spike timing^4,5^, and the order and timing of spikes carry information that firing rates alone do not^6,7^. Two-photon calcium imaging^8^ has become the dominant way to record from large, genetically identified populations in behaving animals^9–15^, and mesoscopes now image tens of thousands of neurons across many cortical areas at once^16–21^. But every gain in the number of neurons is paid for in time. A scanning microscope visits each neuron once per frame, so imaging more neurons, more planes or a larger field of view lowers the frame rate, to 3–10 Hz in typical mesoscope experiments and to about 1 Hz in the largest volumes and in whole-brain imaging^16–18,22^. A single frame then spans 100–1,000 ms, and the fine temporal structure of neural activity appears to be lost.

Spike inference was developed to undo the slow kinetics of calcium indicators^23–31^, by deconvolution^24–26,32^, by Bayesian inference on biophysical models^27,28^ or by deep learning trained on simultaneous imaging and electrophysiology^29–31^. Yet none of these methods escapes the frame clock. Their outputs are defined on the imaging frames or on a fixed resampled grid, and spikes placed between frames inherit the frame’s timing. As shown below, on ground truth their spikes fall within the frame little or no better than if they had been placed there at random. Existing spike inference therefore reports little about timing finer than the frame, a limit set by acquisition rather than by biology.

There is reason to think this limit is not fundamental. Super-resolution, recovering structure finer than the sampling grid, is possible whenever the signal is known to be simple enough^33^. Localization microscopy, for example, resolves single molecules far below the diffraction limit because each light source is a point^34,35^, and deep networks recover detail beyond the pixel grid by learning what the underlying signal looks like^36,37^. Spikes are an unusually favorable case. Each is an all-or-none event that evokes a calcium transient of stereotyped shape, and the frames that follow sample its rise and decay differently depending on where within its frame the spike occurred. The trace as a whole therefore carries the spike’s position within the frame, even though no single frame reveals it, and in an idealized model the all-or-none constraint alone makes a spike train on a fine time grid recoverable from frame-rate samples^38^. A model that learns the kinetics and noise of each indicator, and the regularities of real spike trains, from simultaneous imaging and electrophysiology should be able to place spikes within the frame.

Here I introduce SETSUNA (Spike Estimation with Temporal Super-resolution, Universal across Neuron types and Acquisition settings), a neural network that reads the timing of spikes from inside the imaging frame, and show that temporal precision need no longer be bought with frame rate alone. The software, trained models and benchmark are released as a resource for inferring spikes from existing and future recordings.

## Results

### A network that learns to read timing inside the frame

SETSUNA takes the fluorescence trace of a neuron together with its context, the frame rate, the noise level (measured from the trace itself), the indicator and, when known, the cell type, and infers spikes on a grid 512 times finer than the frame (Fig. 1a–c and Extended Data Fig. 1). I designed the network around what makes a spike identifiable in a calcium trace. Each frame’s ΔF/F sample is mapped to 24 learned channels, and the context is added to every frame at the input, so that every later operation reads the trace in light of the frame rate, the noise, the indicator and the cell type. The evidence for a spike then lies at two time scales. Its signature is local, a rise over a few frames followed by an indicator-specific decay, but whether a given rise is a spike, and how many spikes it holds, depends on context spread over seconds, such as the baseline, the noise and the overlapping transients of neighboring spikes. Each layer of the network therefore takes these in turn (Fig. 1c). A convolution block first reads the local shape. It filters each channel over 15 frames with its own kernel, much as a matched filter picks out a transient of known form, and then mixes the channels at each frame, a factorization that keeps the block small enough to learn from limited ground truth. A local self-attention block then places each frame in its context. A convolution weights neighboring frames by their distance alone, whereas attention weights them by what they contain, so a frame can draw on an isolated transient or a quiet stretch of baseline seconds away to calibrate the amplitude of a spike and the level of the noise, wherever these happen to lie. Attention is limited to a window defined in seconds, long enough to span several decay times of every indicator but short enough that unrelated activity far away does not intrude and the computation stays bounded. A feed-forward block finally combines the channels nonlinearly at each frame, with the same weights at every frame, turning the local and contextual evidence into the representation passed to the next layer. Each block adds its output to its input, so every layer refines the representation rather than replacing it. The pairing of convolution with self-attention follows the conformer developed for speech recognition^39^, but the layer is built for spike inference rather than taken as is. Its blocks run from local shape to context to combination, attention is confined to a window set in seconds, positions are encoded by time in seconds so that the same interval between two events is represented identically at every frame rate, and the whole network has about a hundredth of the parameters of the smallest speech conformer. Two such branches process the trace in parallel, and a gate driven by the frame rate and the noise level mixes their outputs (Fig. 1b). The two branches let one network specialize by frame rate without hard boundaries between regimes, and after training the gate indeed shifts weight from one branch to the other as the frame rate rises (Fig. 1b, inset). Each branch ends in two output heads, and the gate mixes their outputs. A count head estimates how many spikes fall in each frame, a number that can exceed one in a burst, and is trained with a Poisson likelihood. A within-frame head estimates, for each of the 512 sub-bins of a frame, the probability that a spike falls there. Because a spike is an all-or-none event, placing it within the frame is a detection problem rather than the regression of a graded rate, so this head is trained with a binary cost, mirroring the all-or-none constraint that in theory makes spike timing recoverable from frame-rate samples^38^. Separating how many spikes a frame holds from where within it they fall lets each be learned from the part of the signal that carries it, and a decoder combines the two into spike times at the timing precision an analysis requires (Extended Data Fig. 2).

**Fig. 1.**
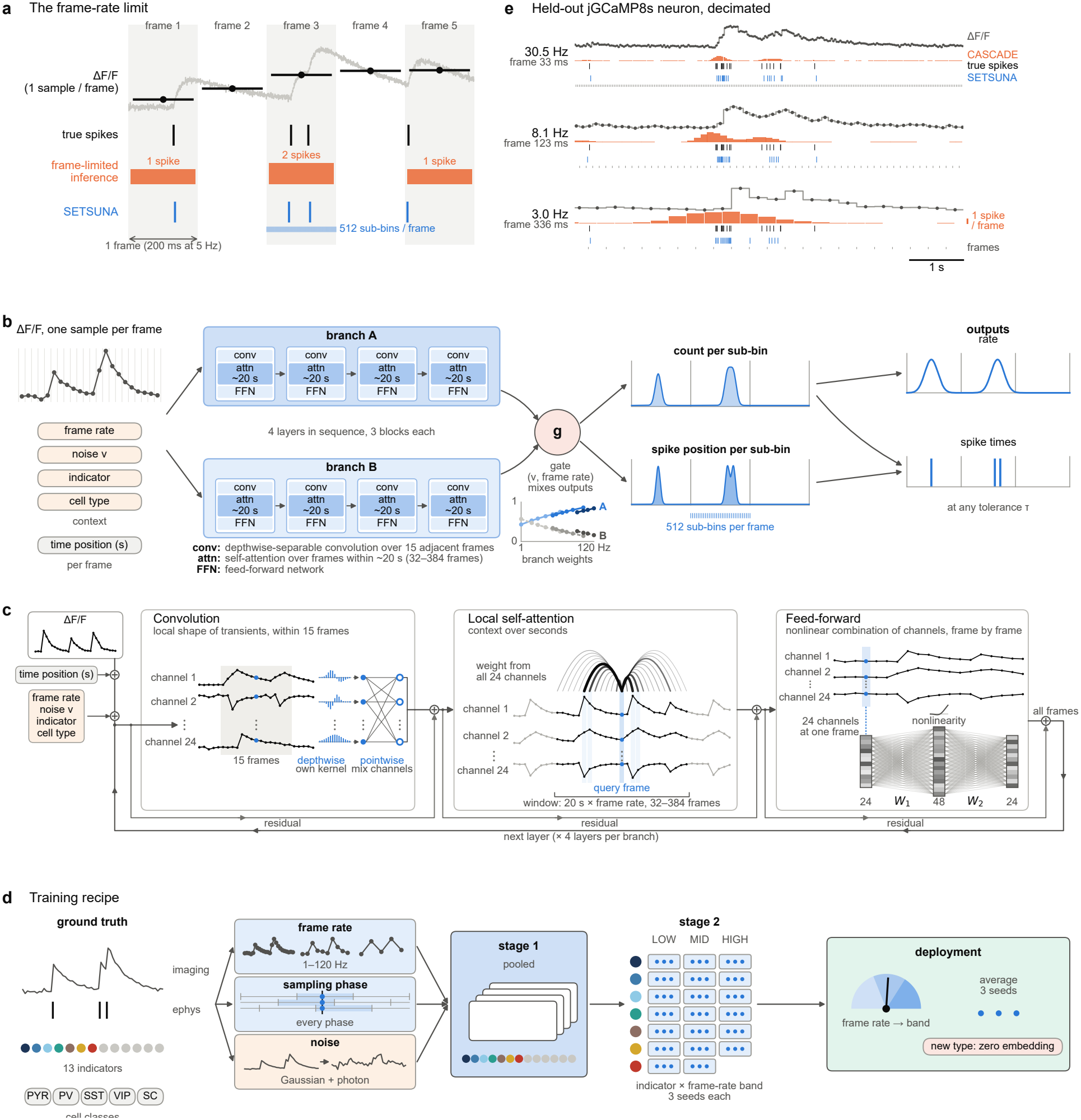
Inferring spike times within the imaging frame. **a**, A scanning microscope samples each neuron once per frame. Frame-limited methods report how many spikes fell in a frame, whereas SETSUNA reports spikes on a grid 512 times finer than the frame. **b**, Network architecture. The ΔF/F window, conditioned on frame rate, noise level, indicator and cell type and on each frame’s time position, passes through two branches of four conformer-style layers whose outputs are mixed by a learned gate, and a count head and a within-frame head feed a decoder matched to the user’s timing tolerance (layer detail in Extended Data Fig. 1). Inset, each branch’s weight against frame rate. **c**, One layer of a branch. ΔF/F is mapped to 24 learned channels (three drawn), and the context and the time position, encoded in seconds, are added (⊕) once before the first layer. A convolution block filters each channel over 15 frames and then mixes the channels, a local self-attention block weights whole frames within a window of 20 s × frame rate (32–384 frames) using all channels, and a feed-forward block combines the 24 channels nonlinearly at each frame with the same weights at every frame. Each block adds its output to its input (residual), and the layer repeats four times in each branch. Traces are illustrative. **d**, Training. Simultaneous imaging and electrophysiology are decimated to 1–120 Hz at every sampling phase and corrupted with noise. A first stage trains on all indicators and a second fine-tunes each indicator and frame-rate band (Extended Data Fig. 3). Dots, the 13 training indicators (colored, the 7 benchmarked). Interneuron and spinal models follow the same recipe on their own populations. **e**, A held-out jGCaMP8s recording decimated to 30, 8 and 3 Hz, with ΔF/F, CASCADE, true spikes and SETSUNA spikes (detection decoder).

The key to training is that the same spike must be seen at every position within the frame. I trained SETSUNA on cell-attached and juxtacellular recordings made during two-photon imaging (406 neurons, 64 h; Supplementary Table 1), covering seven benchmarked indicators, inhibitory interneurons and spinal cord neurons, plus six further indicators used only in training. Each recording was decimated to frame rates from 1 to 120 Hz at every sampling phase of the frame clock, so that each true spike falls at every position within the frame across training copies, and corrupted with the range of noise found in real experiments (Fig. 1d and Extended Data Fig. 3). Figure 1e shows the result on a held-out recording decimated from 30 to 3 Hz.

All evaluations used neurons the model had never seen. Neurons were split into five disjoint folds, and each was scored by a model trained without it. I compared SETSUNA with five widely used methods spanning deep learning (CASCADE^29^, ENS2^30^), deconvolution (OASIS^25^) and Bayesian inference on biophysical models (MLSpike^27^, C-SPIKES^28^), each run on the same traces with its own published recipe and, for the deep-learning methods, retrained for each indicator on the same training neurons (Methods). CASCADE requires a separately trained specialist model for each combination of frame rate and noise level, whereas SETSUNA takes both as inputs, so that one model serves a continuous range of frame rates and noise levels.

### The network learns how recordings differ

Inside the trained network, the physics of the measurement is laid out in an orderly way (Fig. 2). Frame rate and noise level occupy separate directions of its internal state (Fig. 2a). Indicators are arranged by their decay time and their brightness, properties the network was never given (Fig. 2b). Directions in the indicator map that predict each property, fitted without an indicator, placed that indicator in the order of its decay time and of its response to a single spike (Fig. 2c), and an indicator left unlabeled falls near the center of the map. Pyramidal neurons are represented apart from every other cell type (Fig. 2d). The network has thus learned, from data alone, the dimensions along which indicators and cells differ, which is what allows it to serve indicators and cell types it was not trained on (see below).

**Fig. 2.**
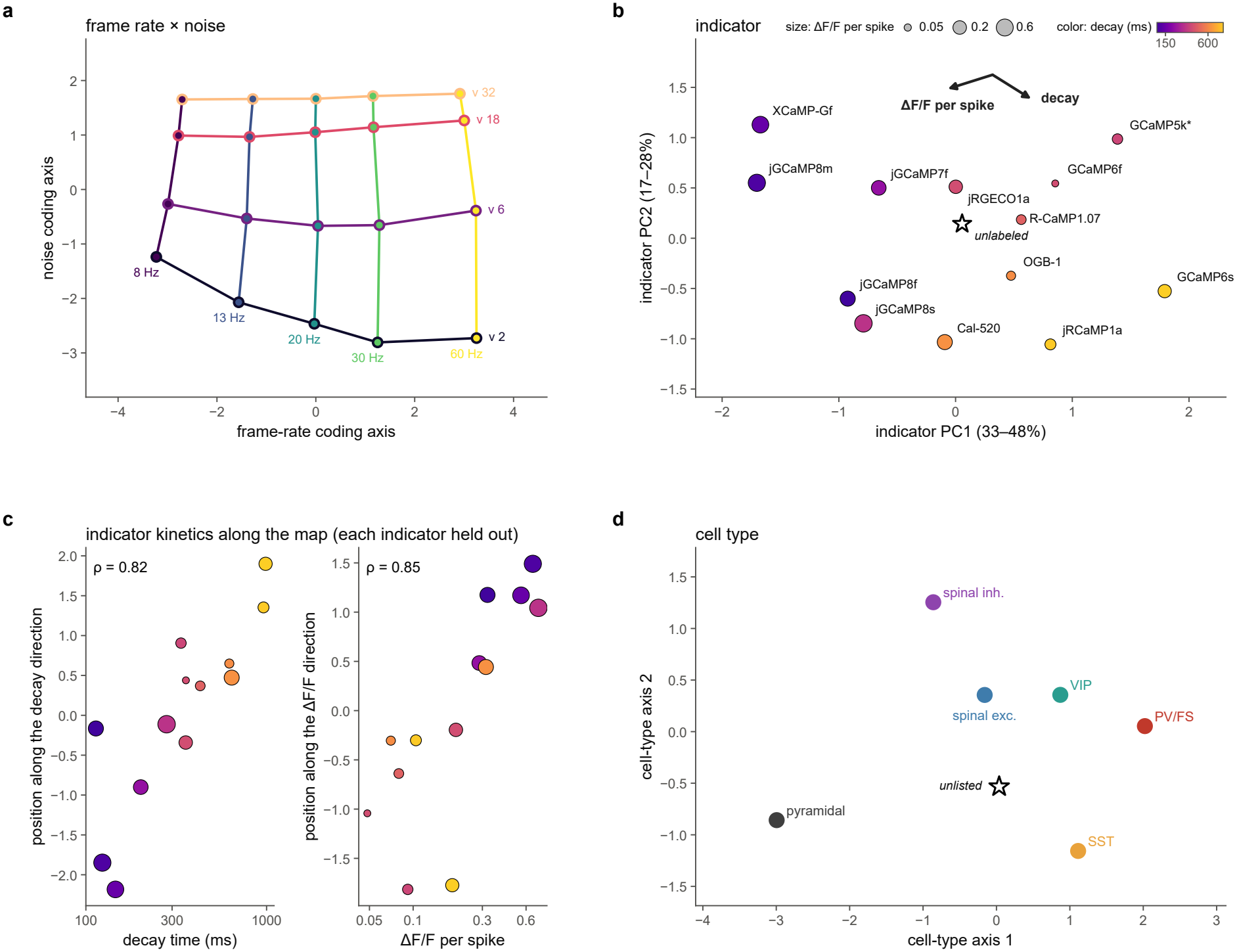
The network learns how recordings differ. Positions from demixed subspace PCA ^15^ of the network’s hidden state for ten jGCaMP8s pyramidal recordings run with every context label, each position cross-validated by fitting the map without that recording, averaged over three models. **a**, Frame rate and noise level on their two coding axes. **b**, Indicators on the first two principal components of their mean states within the indicator subspace (percentages, variance explained across the three models). Color, decay time; size, ΔF/F per spike; star, an unlabeled indicator; asterisk, decay time estimated from nine recordings. Arrows, the directions in this plane that best predict log decay time and log ΔF/F per spike (least squares over the 13 indicators). **c**, Each indicator’s position along the directions of (b) fitted without that indicator, against its decay time (left) and ΔF/F per spike (right). Spearman ρ over 13 indicators. P = 0.002 (decay time) and P = 0.001 (ΔF/F per spike), one-sided permutation tests repeating the whole leave-one-out procedure (20,000 permutations). **d**, Cell types on the first two principal components of their mean states within the cell-type subspace. Star, an unlisted cell type.

### Spike timing can be read from inside the imaging frame

To ask whether inferred spikes carry any information about when within a frame a spike occurred, I compared each method’s spikes with a copy in which every spike was moved to a random position within its own frame (Fig. 3b, inset). Spikes that carry only frame-level information score the same before and after the move, and spikes that carry timing within the frame score higher before it. The ratio of the two scores, the within-frame gain, measures that information.

**Fig. 3.**
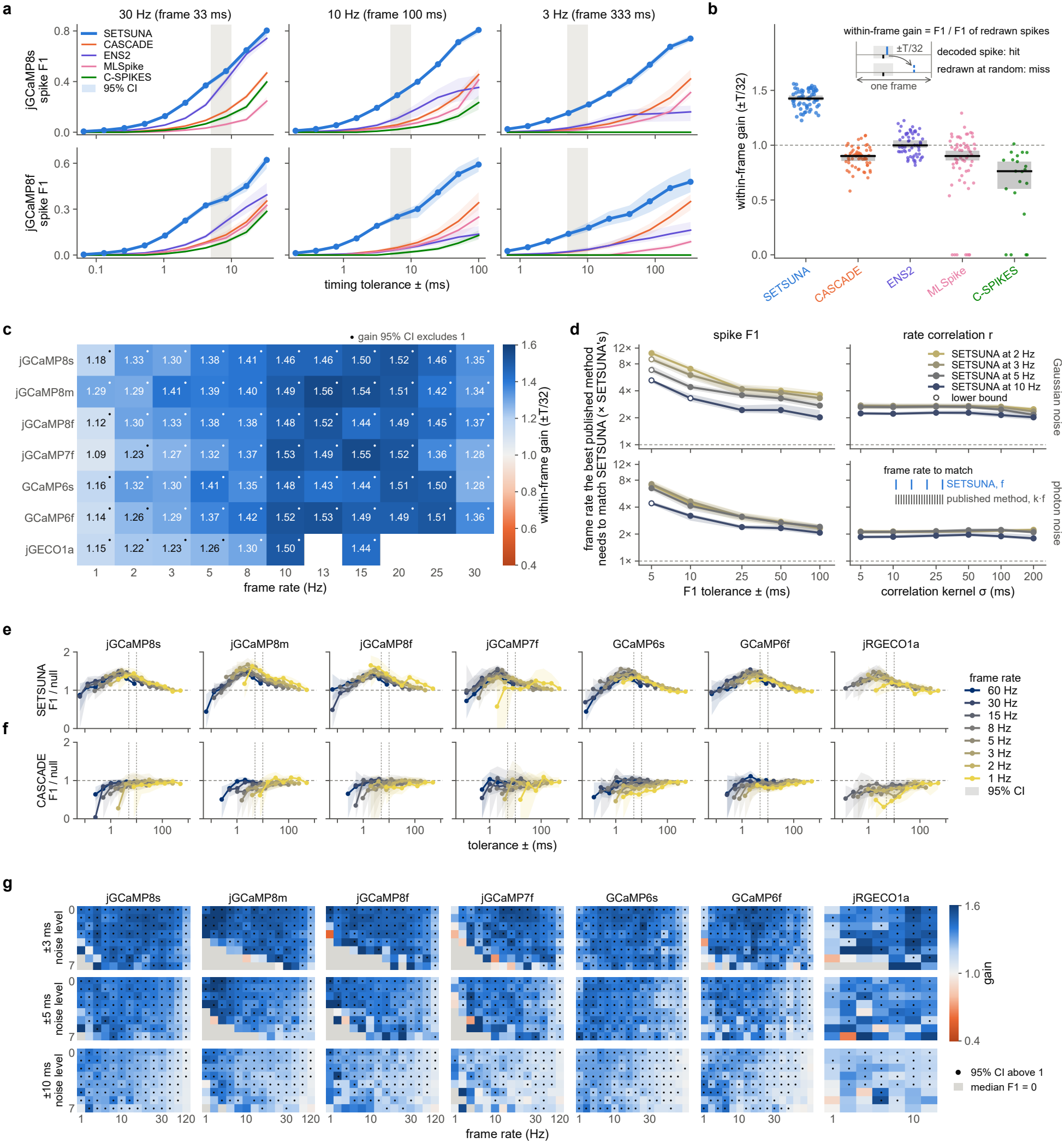
Spike timing within the imaging frame is recoverable, equivalent to imaging at several times the frame rate. Panels a–c, e and f use the lowest noise level. **a**, Spike F1 against timing tolerance for the slow and fast jGCaMP8 variants, jGCaMP8s and jGCaMP8f, at 30, 10 and 3 Hz. Gray band, 5–10 ms. **b**, Within-frame gain (F1 divided by the redrawn F1, tolerance ±1/32 frame) for every indicator and frame rate of 3–30 Hz. Bars, medians; boxes, 95% CI of the median; dashed line, chance. **c**, SETSUNA’s within-frame gain by indicator and frame rate. Dots, 95% CI excludes 1. **d**, Frame rate at which the best published method matches SETSUNA, as a multiple of SETSUNA’s frame rate (geometric mean over the seven indicators; each indicator in Extended Data Fig. 5), against timing tolerance and correlation kernel, under Gaussian and photon noise (scores averaged over noise levels; Methods). Open circles, lower bounds (for at least one indicator the published method did not match SETSUNA even at the highest frame rate available). **e**,**f**, F1 relative to the within-frame null against tolerance for SETSUNA (e) and CASCADE (f), one line per frame rate; points where the median F1 is zero are omitted. **g**, SETSUNA’s within-frame gain at ±3, 5 and 10 ms for each indicator, frame rate and noise level. Dots, 95% CI above 1. Insets sketch each measure. Bands, boxes and dots, 95% CIs from a neuron bootstrap (2,000 resamples within cross-validation folds). n as in Fig. 4a. In (b), SETSUNA’s median gain exceeds 1 and that of each published method (P < 0.001), and C-SPIKES’s own spikes fall below chance (median gain 0.76). In (c), 72 of 73 cells have P ≤ 0.015 (two-sided bootstrap). Spike measures use, for CASCADE and MLSpike, CASCADE’s discretizer applied to their four-fold upsampled rate (their best shot at timing within the frame; Methods), and for ENS2 and C-SPIKES, their own spike output.

Spikes from published methods carried little of it. Their within-frame gain sat at or near chance, and even the strongest exceeded chance in only a minority of conditions (Fig. 3b,e,f and Extended Data Fig. 4). Even ENS2, which by design resamples every recording to 60 Hz and so places its spikes on a grid finer than the frame, carried no timing within the frame, its within-frame gain sitting at chance (Fig. 3b). SETSUNA’s spikes carried timing within the frame for every indicator at every frame rate from 30 Hz down to 2 Hz, and for six of the seven indicators even at 1 Hz, where a single frame lasts a full second (Fig. 3b,c).

Within 5–10 ms, SETSUNA’s spikes matched the true spikes far more often than those of published methods at every frame rate shown (Fig. 3a). This timing is worth a higher frame rate. For spike times within 5 ms, SETSUNA imaging at 5 Hz matched the best published method imaging at about seven times the frame rate (Fig. 3d). The advantage grew as the frame rate fell. At 2 Hz SETSUNA matched published methods imaging at seven to ten times the frame rate, about 15 to 20 Hz (Fig. 3d and Extended Data Fig. 5). The advantage was largest at the finest timescales, where frame-limited methods are blind, but it extended to firing rates, which make no use of timing within the frame.

The timing reflects information about each individual spike rather than a favorable subset of spikes or a fixed placement habit. It held for isolated spikes as well as for bursts (Extended Data Fig. 6), persisted as noise was added (Fig. 3g), and disappeared when SETSUNA’s own within-frame positions were shuffled among its spikes, a control that preserves any preference for particular positions in the frame (Extended Data Fig. 6).

### Accurate and fast inference across indicators, frame rates and noise

On the conventional measures of spike inference, correlation with the true spike train and spike detection, SETSUNA was more accurate than every published method for every indicator over frame rates from 1 to 30 Hz, its lead held under added noise and under photon shot noise (Fig. 4a–f and Extended Data Fig. 7), and its spike counts were stable across frame rates and noise levels and at least as close to the truth as those of the best published methods (Extended Data Fig. 8). ENS2, often the strongest published method on spike timing, inferred several times too many spikes, two to fifteen times the true count depending on the indicator (Extended Data Fig. 8). SETSUNA processes an hour of recording from 10,000 neurons in about a minute on a single GPU, hundreds of times faster than the fastest published method that returns spike times (Fig. 4g).

**Fig. 4.**
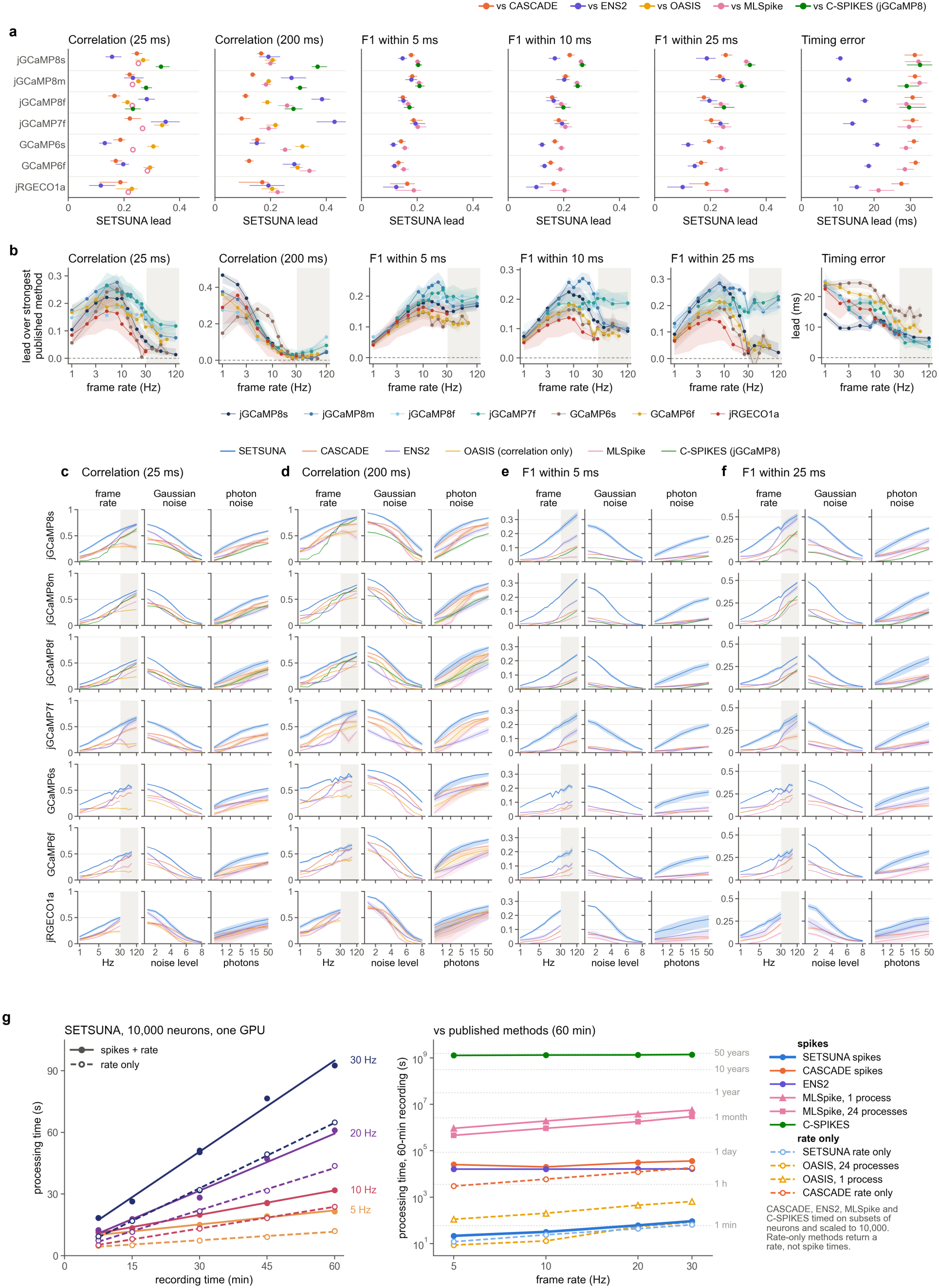
Accuracy beyond every published method across indicators, frame rates and noise, at high speed. **a**, SETSUNA’s lead over each published method (CASCADE, ENS2, OASIS, MLSpike and, for jGCaMP8 indicators, C-SPIKES) for each indicator and metric (correlation with 25 and 200 ms kernels, F1 within 5, 10 and 25 ms, and timing error), at 1–30 Hz and noise levels ν ≤ 30, averaged first over the noise levels of each frame rate and then over frame rates (Methods). All 151 95% CIs lie above zero (each P < 0.001, one-sided bootstrap, unchanged by Benjamini–Hochberg correction). n = 39, 42, 36, 22, 79, 79 and 11 neurons (jGCaMP8s, jGCaMP8m, jGCaMP8f, jGCaMP7f, GCaMP6s, GCaMP6f, jRGECO1a) in five neuron-disjoint folds. **b**, Lead over the strongest published method against frame rate, 1–120 Hz, averaged over the noise levels with ν ≤ 30 at each frame rate (shaded, above 30 Hz). **c–f**, Correlation with a 25 ms (c) and 200 ms (d) kernel and F1 within 5 ms (e) and 25 ms (f) for each indicator and method, against frame rate (left; mean over the eight Gaussian noise levels), added Gaussian noise (middle; mean over frame rates of 1–30 Hz; level 1, the recordings’ noise floor) and photon shot noise (right; mean over frame rates of 1–30 Hz). Bands, ± SEM across folds (frame rate, Gaussian noise) or 95% CI (photon noise; neuron bootstrap, 2,000 resamples). Above 30 Hz only neurons recorded fast enough are included (none for jRGECO1a). OASIS returns no spike times and is scored on correlation only. CASCADE and MLSpike are scored on spikes from CASCADE’s discretizer applied to their four-fold upsampled rate (their best shot at timing within the frame; Methods), and ENS2 and C-SPIKES on their own spike output. **g**, Processing time on one GPU for 10,000 neurons against recording duration (left) and, for one hour of recording, against frame rate for each method (right; log axis). Bars, range over runs.

### Single-trial dynamics at low frame rates

The value of timing within the frame shows most clearly on single trials, where averaging cannot rescue a misplaced spike. I asked how well inferred activity reconstructs responses to drifting gratings in mouse primary visual cortex, using neurons recorded with cell-attached electrophysiology during two-photon imaging^40,41^, with the imaging decimated from its native 122 Hz down to 1 Hz (Methods).

On single trials, SETSUNA’s spikes followed the true spikes from trial to trial, whereas existing methods added spurious spikes, missed real ones or scattered them across the response (Fig. 5a). Across neurons, SETSUNA tracked how each trial departed from the average response more closely than any existing method at every frame rate from 30 Hz down, and at 8 Hz its correlation with the true trial-to-trial variation was 0.54, against at most 0.33 (Fig. 5b). Its spikes also separated responding from silent trials better and placed the first spike of each response closer to the true one, and it reproduced the shape of the trial-averaged response most closely (Fig. 5b).

**Fig. 5.**
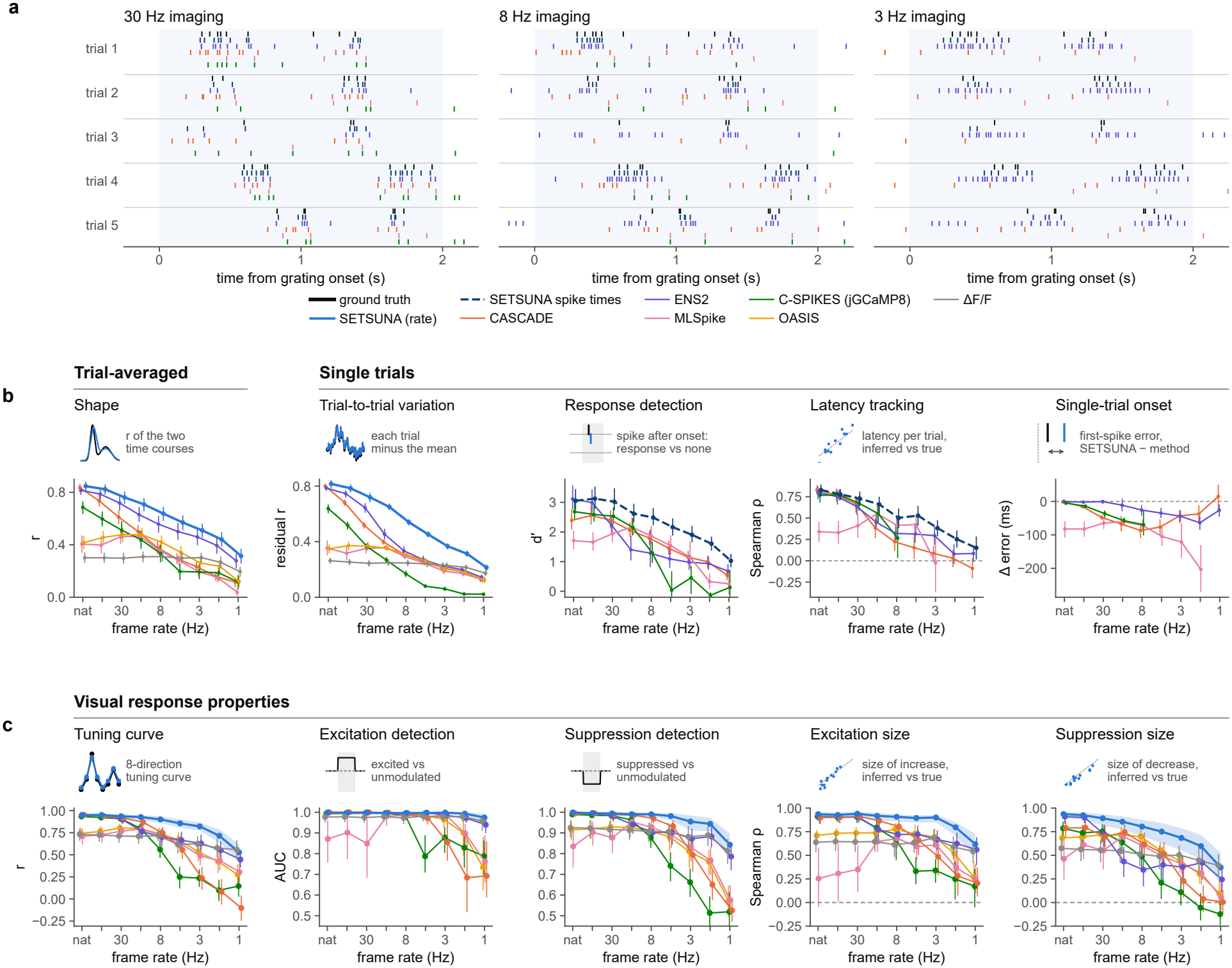
Single-trial responses and visual response properties are recovered at low frame rates. **a**, Five example preferred-direction trials of a jGCaMP8s neuron imaged at 30, 8 and 3 Hz. Each trial shows, from top, the true spikes and the spikes inferred by SETSUNA, ENS2, CASCADE, MLSpike and C-SPIKES. All measures use the lowest noise level. **b**, Against frame rate, the shape of the trial-averaged response (correlation with ground truth) and four single-trial measures, namely trial-to-trial variation (correlation of each trial’s deviation from the mean), response detection (d′, responding versus silent trials), latency tracking (Spearman correlation of first-spike latency across trials) and single-trial onset (first-spike error, SETSUNA minus each method). **c**, Tuning-curve correlation, detection of excited and of suppressed responses (AUC) and the size of each (Spearman ρ with ground truth). Rate measures use each method’s inferred rate, and timing and event measures its spike times (SETSUNA, detection decoder; CASCADE and MLSpike, CASCADE’s discretizer applied to their four-fold upsampled rate, their best shot at timing within the frame; ENS2 and C-SPIKES, their own spike output). Insets sketch each measure (black, ground truth; blue, a method). Error bars and bands, 95% bootstrap CIs of the mean across neurons (2,000 resamples). A point is omitted where fewer than three neurons had enough trials with an inferred response (five for latency tracking, three for single-trial onset), which happened below 8 Hz for C-SPIKES and, for MLSpike, at 2 Hz and below in latency tracking and at 1 Hz in single-trial onset, because these methods returned few spikes at low frame rates. n = 72 GENIE neurons (59 for C-SPIKES) in (b) and 52 jGCaMP8 neurons in (c). SETSUNA exceeded every published method (P < 0.05, paired neuron bootstrap, 2,000 resamples, two-sided) at every frame rate from 60 to 1 Hz in shape and trial-to-trial variation, from 30 to 1 Hz in response detection, from 8 to 2 Hz in single-trial onset, from 30 to 2 Hz in tuning-curve correlation and suppression size, at 30 Hz and from 8 to 2 Hz in suppression detection, and from 8 to 2 Hz in excitation size.

This fidelity carried over to the response properties that experimenters compute. SETSUNA’s tuning curves remained close to the true tuning as the frame rate fell, with a correlation of 0.71 at 2 Hz, where those of existing methods degraded (Fig. 5c). It detected which neurons a stimulus suppressed, a weaker signal than excitation and harder to detect, and estimated how strongly each neuron was excited or suppressed more accurately than existing methods at low frame rates (Fig. 5c). Suppression is a known weak point of calcium imaging. Neurons are often suppressed from low baseline firing rates, and because calcium indicators respond supralinearly to spikes^42^, the resulting decrease in fluorescence is small, so analysis pipelines and spike-inference methods, including MLSpike and CASCADE, tend to miss decreases in activity^43^. SETSUNA recovered how strongly each neuron was suppressed more accurately than every published method, and than ΔF/F itself, at every frame rate from 30 to 2 Hz (Fig. 5c). Spike inference is worth running only if its output describes the neuron better than the fluorescence it starts from. SETSUNA’s output did. It reproduced the trial-averaged response and the trial-to-trial variation more faithfully than ΔF/F at every frame rate, gave more accurate tuning curves, response sizes and detection of suppression at every frame rate down to 2 Hz, and no measure favored ΔF/F at any frame rate (Fig. 5b,c). Existing methods did the opposite at low frame rates, and at 3 Hz most of them recovered these properties less accurately than ΔF/F itself (Fig. 5c). Response properties computed from SETSUNA’s output can therefore be read as statements about the neurons’ spikes at frame rates where those computed from other methods cannot.

### One model for new indicators and cell types

New indicators and newly targeted cell types appear faster than simultaneous electrophysiology can be collected for them, and existing methods need such ground truth to be trained or tuned. Having learned the dimensions along which indicators and cells differ (Fig. 2), SETSUNA should need less of it. With ground truth for their cell type and indicator, it was the most accurate method on inhibitory interneurons and on spinal cord neurons, apart from one tie, placing spinal spikes within about 5 ms where the best alternative managed about 30 ms (Fig. 6a). I then withheld an indicator, a cell type or both entirely from training (Fig. 6b). In most populations this cost SETSUNA little (Extended Data Fig. 9), and even with no ground truth for a population’s indicator or cell type it detected spikes within 5 ms more accurately than CASCADE trained with that ground truth, in 21 of 22 comparisons (Fig. 6b). One model can therefore serve a new indicator or cell type as soon as it is used.

**Fig. 6.**
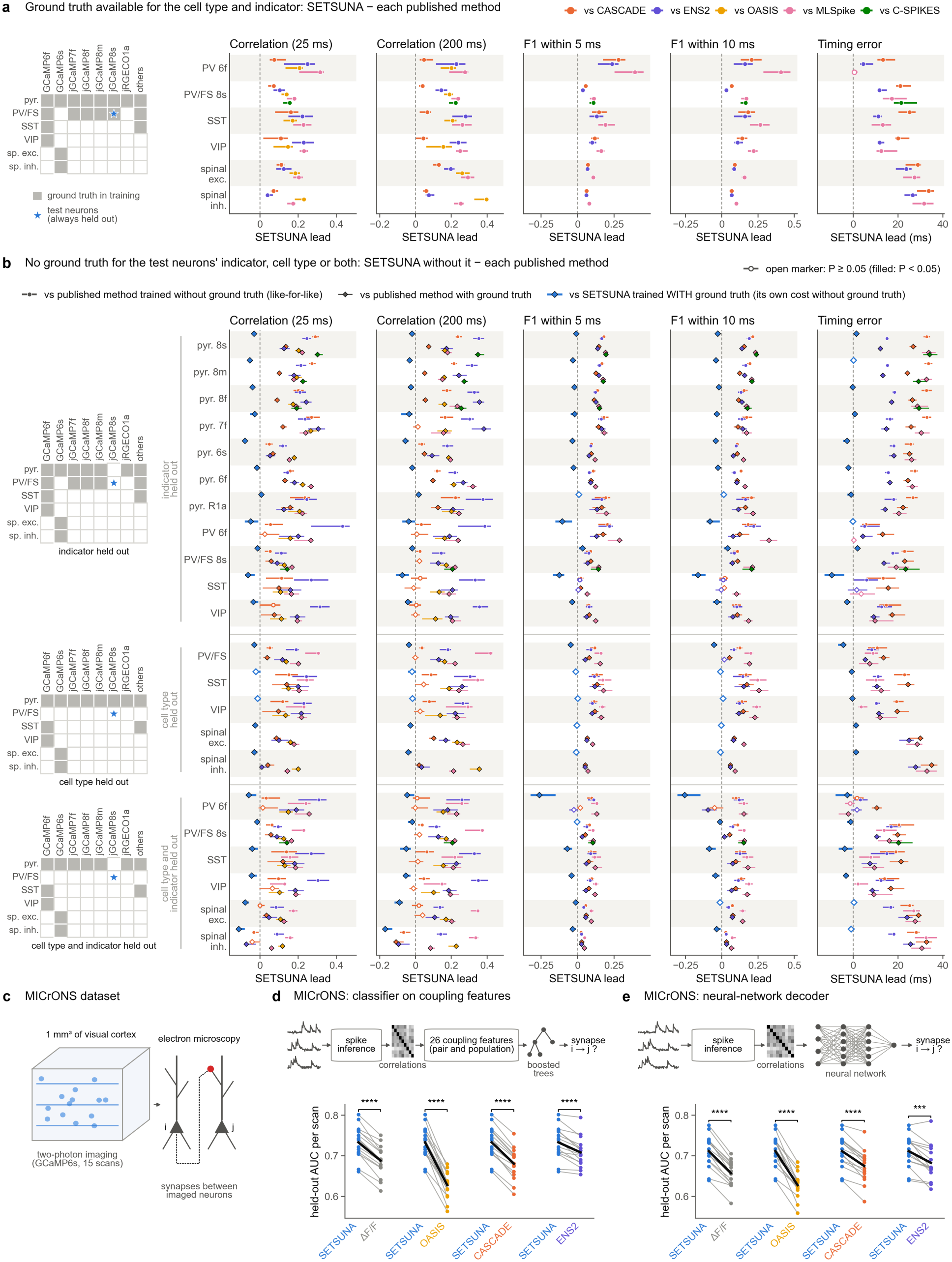
Inference generalizes to new cell types and indicators, and the inferred activity carries more of the coupling associated with synaptic connectivity. Schematics show the training ground truth as cell types × indicators (gray, used in training; star, the test neurons, always held out). **a**, With ground truth for the test neurons’ cell type and indicator, for interneurons (PV, PV/FS, SST, VIP) and spinal cord neurons, SETSUNA minus each published method on correlation (25 and 200 ms kernels), F1 within 5 and 10 ms and timing error, means over 1–30 Hz and ν ≤ 30. **b**, Without ground truth for the indicator, the cell type or both, SETSUNA without it minus each published method trained under the same constraint (circles) or with it (diamonds). Blue diamonds, SETSUNA without it minus SETSUNA with it, the cost of the missing ground truth (published methods’ own costs in Extended Data Fig. 9). Means over 1– 30 Hz and ν ≤ 30, as in (a). Spike measures use, for CASCADE and MLSpike, CASCADE’s discretizer applied to their four-fold upsampled rate (their best shot at timing within the frame; Methods), and for ENS2 and C-SPIKES, their own spike output. Paired 95% CIs from a neuron bootstrap (2,000 resamples within folds). Intervals excluding zero have P ≤ 0.013 (a). In (b), filled markers have P < 0.05 (P ≤ 0.001 for pyramidal neurons with the indicator held out) and open markers P ≥ 0.05, two-sided. **c**, The MICrONS dataset ^47^, with two-photon imaging (GCaMP6s, 15 scans) of a cubic millimeter of mouse visual cortex whose synapses were reconstructed by electron microscopy. **d**, Coupling features computed from each method’s inferred activity, classified by gradient-boosted trees into synaptically connected and unconnected pairs within 300 µm. Held-out-scan AUC per scan (gray lines join a scan; black, means). **e**, As (d), with a neural-network decoder reading each neuron’s coupling to the whole imaged population. ****P < 0.0001, ***P < 0.001, two-sided Wilcoxon signed-rank test over 15 scans.

### Inferred activity and synaptic connectivity

Finally, I asked whether more accurate spike inference makes population activity more informative about the circuit that generates it, since coupling between the activity of neurons accompanies synaptic connectivity^44–46^. The MICrONS dataset^47^ pairs two-photon imaging of neurons in a cubic millimeter of mouse visual cortex with an electron-microscopic reconstruction of the synapses between them (Fig. 6c). From each method’s inferred activity, I summarized how strongly and how selectively each pair of nearby neurons is coupled to each other and to the rest of the population^48^, and trained a classifier to separate synaptically connected from unconnected pairs, holding out one imaging scan at a time (Methods). Connected pairs were separated more accurately from SETSUNA’s activity than from that of any other method, both with hand-designed coupling features and with a network trained end to end on the activity (Fig. 6d,e).

## Discussion

The frame rate of calcium imaging has long been treated as a hard limit on the temporal resolution of the data. The results here show that much of that limit lies in the analysis rather than in the measurement. Existing spike-inference methods inherit the frame clock because nothing in their training or output forces them to look inside the frame. A network trained across frame rates on simultaneous electrophysiology, and asked to report spikes on a grid far finer than the frame, learns to read the timing that the indicator’s rise and decay still carry. The result is both a large gain in accuracy, on every standard measure and across indicators, frame rates and noise levels, and a different kind of output, in which a spike’s position within the frame is information rather than guesswork. At low frame rates this difference decides whether spike inference is worth running at all. There, existing methods recovered tuning, response sizes and suppressed responses less accurately than the ΔF/F they were inferred from, which may be one reason many large-scale studies analyze the fluorescence directly. SETSUNA’s output described these responses more accurately than ΔF/F down to 2 Hz and was never outperformed by it, so that spike inference adds to the recording rather than subtracting from it.

This changes the trade-off at the heart of large-scale imaging. Because a frame can be widened without losing the timing within it, experiments can spend their temporal budget on more neurons, more planes or a larger field of view. For spike times within 5 ms, a recording at 2 to 10 Hz is as informative as one made at five to ten times the frame rate with the same noise per frame, and even for firing rates, which make no use of timing within the frame, it is worth about two to nearly three times the frame rate. For a scanning microscope, whose frame rate trades directly against the number of neurons and planes it can cover, this means recording several times more neurons at the same accuracy. And because SETSUNA processes an hour of data from 10,000 neurons in under 100 s, these gains come at no practical cost.

The results also bear on how future sensors are judged. Indicator development has prized faster kinetics, in part because frame-limited analysis cannot resolve timing that a slow transient spreads across frames. Yet timing within the frame was recovered about as well from slow indicators as from fast ones (Fig. 3c), and among the jGCaMP8 variants, which share one design but differ in speed and in the size of the response to a single spike, accuracy followed the size of that response rather than speed. The slower but brighter jGCaMP8s was inferred as accurately as the fast and bright jGCaMP8m, and more accurately than the fast but dimmer jGCaMP8f (Figs. 2b and 4). When spike inference can read timing within the frame, a large and reliable response to each spike may matter more than a fast one.

Because the network learns how indicators and cell types differ rather than memorizing each one, it can be applied to a new indicator or cell type before any ground truth exists for it, and a few simultaneous recordings, once available, can improve it further.

The principle extends beyond neuroscience. Whenever discrete events are observed through a slow, blurred and coarsely sampled measurement, as with other fluorescent sensors, photon counting, physiological monitoring or seismic and astronomical transients, the same approach can recover event timing far below the sampling interval, much as localization microscopy recovered structure far below the diffraction limit. Recordings already made at low frame rates hold timing information that can now be extracted. Within the limits set by signal and spike density, questions that have so far required electrophysiology, such as the relative timing of neurons’ responses and the latency of activity across an area, become open to imaging of large populations of identified neurons.

## Online Methods

### Ethics

This study analyzed only previously published, publicly available data and involved no new experiments with animals. The simultaneous imaging and electrophysiology recordings (Supplementary Table 1) were made in mice (*Mus musculus*), in primary visual cortex in vivo and in acute slices, in primary somatosensory cortex, in hippocampal area CA3 and in the spinal dorsal horn^29,31,40–42,49–59^, and the MICrONS^47^ and mesoscope^60^ datasets were recorded in mouse visual cortex. Strain, sex, age and the approval of animal procedures are described in the original publications. Zebrafish recordings of the CASCADE ground-truth collection were not used.

### Ground-truth data

SETSUNA was trained and evaluated on publicly available recordings in which two-photon calcium imaging and cell-attached or juxtacellular electrophysiology of the same neuron were acquired simultaneously (Supplementary Table 1). Pyramidal-neuron ground truth comprised GENIE recordings in mouse primary visual cortex of jGCaMP8s (39 neurons, 184 recordings, 8.3 h), jGCaMP8m (42 neurons, 191 recordings, 8.8 h), jGCaMP8f (36 neurons, 140 recordings, 6.2 h)^41^ and jGCaMP7f (22 neurons, 65 recordings, 2.9 h)^40^; GCaMP6s (79 neurons, 113 recordings, 6.6 h) and GCaMP6f (79 neurons, 113 recordings, 6.4 h) recordings from the GENIE project^42^, the Allen Institute^50^, the spikefinder collection^51^ and Wei et al.^52^; and jRGECO1a recordings (11 neurons, 27 recordings, 2.0 h)^49^ — in total 308 neurons, 833 recordings and 41.1 h, at native frame rates of 30–180 Hz. Interneuron ground truth comprised parvalbumin-positive (PV) neurons expressing GCaMP6f (17 neurons, 45 recordings, 4.1 h; 13 of the neurons recorded in vitro) and fast-spiking interneurons (PV/FS) expressing jGCaMP8s (9 neurons, 44 recordings, 2.0 h)^41^, and somatostatin-positive (SST; 17 neurons, 83 recordings, 6.2 h) and VIP-positive neurons (11 neurons, 44 recordings, 4.2 h) expressing GCaMP6f. All GCaMP6f interneurons except four PV neurons recorded in vivo^29^ were recorded in slices of visual cortex^53^; both sets are distributed with the CASCADE ground-truth collection^29^. Spinal cord ground truth comprised 21 excitatory and 23 inhibitory dorsal-horn neurons expressing GCaMP6s (66 and 65 recordings, 3.2 and 3.4 h; native 2.5–55 Hz), distributed with the CASCADE ground-truth collection^54^. The full corpus therefore contained 406 neurons, 1,180 recordings and 64.3 h of simultaneous recording. The first, pooled training stage (below) additionally used the pyramidal-cell recordings of six further indicators in the CASCADE collection^29^, which are not evaluated in this study, namely OGB-1^61^ (37 neurons, mouse visual cortex^31,55^), Cal-520^56^ (8, mouse somatosensory cortex^56^), GCaMP5k^57^ (9, mouse visual cortex^57^), R-CaMP1.07^62^ (13, mouse hippocampal CA3 and somatosensory cortex^58,59^), jRCaMP1a^49^ (9, mouse visual cortex^49^) and XCaMP-Gf^63^ (8, mouse visual cortex^41^), 84 neurons in total. The interneuron models were also trained, without these neurons being evaluated, on OGB-1 recordings of PV (7 neurons) and SST interneurons (5 neurons)^55^ and on fast-spiking interneurons recorded with jGCaMP7f^40^ (1 neuron), jGCaMP8f^41^ (3), jGCaMP8m^41^ (2) and XCaMP-Gf^63^ (2) from Zhang et al.^41^, from the same collection. All data analyzed in this study were previously published; animal procedures were approved and performed in the original studies, and no new animal experiments were done.

ΔF/F traces were used as provided with the CASCADE ground-truth collection^29^ where available. For the Allen Institute recordings ΔF/F was 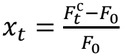, with 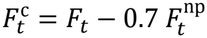 the neuropil-corrected fluorescence and *F*_0_ its 20th percentile; for the recordings of Wei et al. (Thy1-GCaMP6s line GP4.3 and Thy1-GCaMP6f line GP5.17), whose dim transgenic cells made a percentile baseline of the corrected fluorescence unstable, ΔF/F was 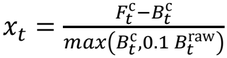, with *B*^*c*^ and *B*^raw^ maximin baselines of the neuropil-corrected (coefficient 0.7) and raw fluorescence (Gaussian smoothing over max(5 frames, 1.5 s), then a rolling minimum and maximum over 60 s). This expresses each trace relative to its own corrected baseline, as for the other datasets, with the denominator floored at a tenth of the raw-fluorescence baseline so that a dim cell beside bright neuropil cannot inflate ΔF/F without bound, and it is the convention of the released software. Three GCaMP6s recordings of two neurons from Wei et al., in which the corrected baseline of these dim cells sat at that floor for about half of the frames, were excluded from training and from the evaluation of every method; both neurons kept two recordings. At deployment the software computes ΔF/F in the same way from somatic and neuropil fluorescence. When a neuron’s raw baseline is at or below zero, which happens when a detector or digitizer offset places the recording’s zero above the level of no light, it first estimates that dark level from the darkest 0.5% of the pixels of the recording’s mean image (or, without an image, of the neurons’ and neuropil median traces) and subtracts it from both fluorescence traces. Before entering the network every trace was standardized per recording,

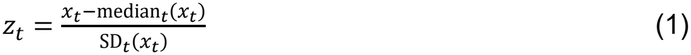

whereas noise was measured on the fractional, unstandardized ΔF/F *x*_*t*_.

Spike times were aligned to the imaging clock from each dataset’s frame and electrophysiology time stamps, with both referenced to the same time origin. The frame rate of each recording was computed from its mean frame interval, 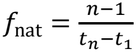 for frame times *t*_1_, …, *t*_*n*_, because the median of quantized time-stamp differences can bias long recordings by tens of milliseconds. Where frame time stamps mark the start of the frame scan, each recording’s frame times were shifted by the scan time of the line through the neuron (median 4.4 ms, range 1.6–7.2 ms, for the GENIE recordings and median 3.2 ms, range 2.1–5.4 ms, for the Allen Institute recordings), and for the recordings of Wei et al., whose frame bins are centered on their time stamps, spike times were placed on the frame clock with a half-frame offset (9.1 ms), the convention of the same laboratory’s earlier recordings in the corpus^42^; datasets that already time-stamp each neuron’s own scan line, or provide no line information, were left unchanged.

### Frame-rate and noise augmentation

Each recording was decimated to a target frame rate *f* by keeping every *s*-th frame,

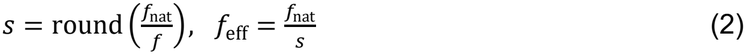

This snapshot sampling reproduces a scanning microscope, which samples each neuron once per frame, rather than averaging frames. The network was conditioned on the achieved frame rate *f*_eff_ rather than on the nominal target, and targets that produced an already used achieved rate were dropped. All *s* sampling phases (starting frames) were used at every rate, so that every true spike appears at every position within the frame across training copies.

Noise was expressed as the standardized noise level of ref. 23, computed on fractional ΔF/F,

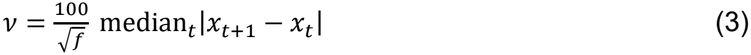

For white Gaussian noise of standard deviation σ (in units of ΔF/F), the frame-to-frame difference has standard deviation 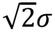 and median absolute value 0.6745 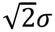, so that

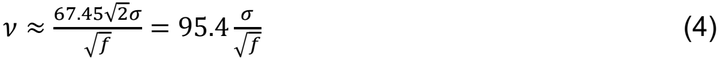

For each indicator I defined a ladder of eight noise levels as eight per-frame noise standard deviations spaced geometrically from the noise σ_0_ of that indicator’s native recordings (the 90th percentile over its recordings) up to 8,

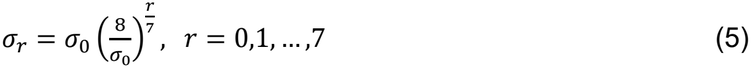

with ν_r_ = 95.4 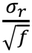 at frame rate *f* (Eq. 4). Because σ_r_ is fixed, each level corresponds to the same per-frame noise at every frame rate (for jGCaMP8s at 30 Hz, ν = 4, 6.5, 10, 18, 29, 50, 85 and 135). Noise was only ever added, so a recording noisier than a level kept its own noise there; at the lowest level about 90% of recordings received added noise. In training, a level ν was drawn from the indicator’s ladder (below), and white Gaussian noise of variance

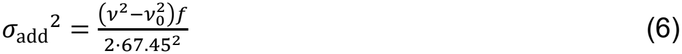

(in ΔF/F units, rescaled to the standardized trace) was added, where ν_0_ is the measured noise level of the decimated clean trace; traces already noisier than the drawn level (ν ≤ ν_0_) were left unchanged, and the network was conditioned on *max*(ν, ν_0_). In a fifth of the windows with Gaussian noise no noise was added, so that the network saw every recording at its own noise as well, and the other windows drew each of the eight levels with equal probability.

In half of the training windows, at both training stages, Gaussian noise was replaced by photon shot noise from a photomultiplier. The ΔF/F trace *x*_*t*_ was converted to detected-photon counts and back,

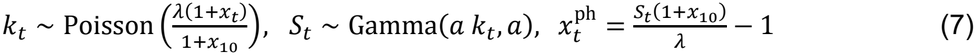

where λ is the mean number of detected photons per frame at the recording’s baseline, *x*_10_ the trace’s 10th percentile (so that 1 + *x*_10_ is the baseline fluorescence relative to *F*_0_), and the photomultiplier pulse heights are gamma distributed with excess noise factor 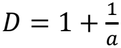. For each window, λ was drawn log-uniformly between 1 and 10 with probability 0.7 and between 0.5 and 50 otherwise, and *D* uniformly between 1.2 and 2.5 (the range measured on two-photon recordings); the noisy trace was standardized like the Gaussian path, and the network was conditioned on ν measured on *x*^ph^ (Eq. 3). In every training window, for both noise models, the noise level given to the network was multiplied by a log-normal factor, ν_in_ = *max*(0.5, ν *e*^0.25 ε^) with ε ∼ *N*(0,1), so that the network does not depend on an exact noise estimate, which at deployment varies with how ΔF/F is computed. At deployment, ν is measured on the trace in the same way, so the network is conditioned on the noise of the recording at hand. Training with photon noise made SETSUNA more accurate on photon-limited traces at a few photons per frame or fewer and cost almost nothing on traces with Gaussian noise (Extended Data Fig. 10).

## Model

SETSUNA maps a window of *W* standardized ΔF/F frames,

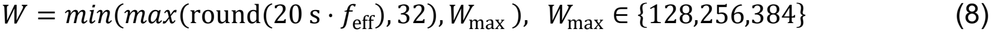

for the low, middle and high frame-rate bands, to two outputs on a grid of *M* = 512 equal sub-bins per frame (Fig. 1b). The achieved frame rate and the measured noise level ν enter through linear projections of their logarithms, and the indicator and the cell type through learned embedding tables of width 24; these context vectors are added to the input channels together with a positional encoding *P* evaluated at the time of each frame (additive conditioning),

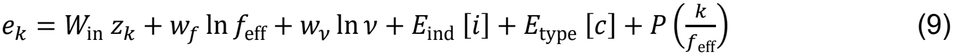

for frame *k* of a window, indicator *i* and cell type *c*. Two encoder branches of identical structure, four conformer-style layers^39^ each (width 24; each layer a convolution block, multi-head self-attention^64^ over a band of half a window on either side of each frame and a feed-forward block), process the conditioned sequence, and a gate computed by a small network φ from the noise level and frame rate mixes their outputs,

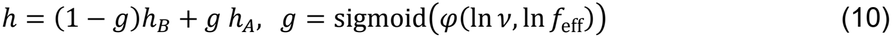

where *h*_*A*_ and *h*_*B*_ are the per-frame outputs of the two branches. Trained jointly with soft gating, the branches specialize by frame rate. In each frame-rate band the gate shifts weight from branch B to branch A as the frame rate rises, from 0.43 for branch A at 1 Hz to 0.84 at 120 Hz (median over indicators and seeds at ν = 8), with little dependence on noise level (the median changes it by at most 0.05 over ν = 1–32; Fig. 1b). Each branch ends in a per-frame head (24 → 24 → 1,024) whose outputs are reshaped into the 512 count and 512 within-frame values of that frame. For frame *k* and sub-bin *m* the two heads return

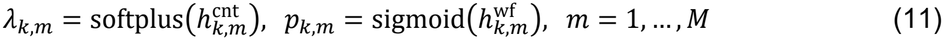

where λ_*k,m*_ is the expected number of spikes in the sub-bin (count head) and *p*_*k,m*_ the probability that a spike falls in it (within-frame head). The network has 101,041 trainable parameters (layer-by-layer diagram with tensor shapes in Extended Data Fig. 1).

Each element of this design addresses a property of the problem. The signature of a spike is local in time, a rise over a few frames followed by an indicator-specific decay, but what makes it identifiable is context spread over seconds, such as the baseline, the noise and neighboring spikes whose transients overlap. Conformer-style layers^39^ combine both scales. The convolution block captures the local shape of each transient, and self-attention^64^ relates each frame to every frame within half a window on either side in a single layer, where a convolutional network would need a deep stack of layers to reach the same context. The window is set in seconds rather than in frames (Eq. 8). At low frame rates, where each frame carries little information, it spans at least 20 s of recording, and at high frame rates the cap of 128, 256 or 384 frames still covers several decay times of every indicator while keeping the cost of attention bounded. The positional encoding is likewise evaluated in seconds, so the same interval between two events is represented identically at every frame rate. Conditioning additively on the exact frame rate and noise level gives the network the two quantities that determine how much of a transient each frame captures and how much of it the noise obscures, and lets one set of weights serve a continuous range of both rather than a model for each combination. The two gated branches let the network specialize by frame rate within a band without hard boundaries between regimes. Predicting on a grid of sub-bins tied to the frame makes the output resolution scale with the frame interval, and separating how many spikes a frame holds (count head) from where within it they fall (within-frame head) lets each be learned from the part of the signal that carries it. The network is deliberately small, which suits the few hundred ground-truth neurons available for training and keeps inference fast.

Separate weights are kept for each indicator and frame-rate band, all initialized from a common first-stage model. The training rates of the bands differ by indicator, and adjacent bands overlap for most indicators. They are 1–13, 8–60 and 40–120 Hz for jGCaMP8f and jGCaMP8m; 1–10, 8–60 and 40–120 Hz for jGCaMP8s and jGCaMP7f; 1–8, 8–50 and 40–120 Hz for GCaMP6f; 1– 3, 3–35 and 40–120 Hz for GCaMP6s; and 1–8 and 8–25 Hz for jRGECO1a, whose recordings were made at 30 Hz (exact training rates in Supplementary Table 2). At deployment each recording is processed by the band whose training range contains its frame rate (the higher band where two overlap), or, where no band contains it, by the band with the nearest training rate on a logarithmic scale. When the indicator or the cell type of a recording has no ground truth in training, its embedding is set to zero, so that the corresponding term drops out of Eq. 9; no separate ‘unknown’ entry is learned.

### Training

Training proceeded in two stages (Fig. 1d). The first stage trained one model on the pyramidal neurons of all thirteen indicators pooled (the seven above and six more, which the indicator-specific models used only in this stage), at frame rates of 1, 3, 10, 15, 35 and 120 Hz with batches drawn uniformly across the frame rates (for the interneuron and spinal families, together with the relevant interneuron or spinal populations); the second fine-tuned it for each frame-rate band, on that indicator’s recordings for the indicator-specific models and on the pooled indicators (and, where applicable, cell types) for the models run without an indicator identity and the interneuron and all-cell-type families. The populations entering each stage of each model family, and what each family holds out, are shown in Extended Data Fig. 3. A true spike at time *t*_*j*_ was assigned to sub-bin

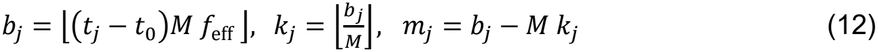

of the decimated frame grid, where *t*_0_ is the time of the window’s first frame; *y*_*k,m*_ denotes the number of true spikes in sub-bin (*k, m*) and *Y*_*k*_ = ∑_*m*_ *y*_*k,m*_, *Λ*_*k*_ = ∑_*m*_ λ_*k,m*_ the true and predicted counts of frame *k*. For the count loss, *y*_*k,m*_ was first smoothed with a Gaussian of 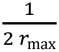, with *r*_max_ between 120 and 480 s^−1^ depending on the indicator (about 1–4 ms); the within-frame target below uses the unsmoothed spikes. The count head was trained with a Poisson negative log-likelihood, a mean squared error between predicted and true per-frame counts after smoothing both with a Gaussian *G* of 1.5 frames, and a small penalty on the predicted count,

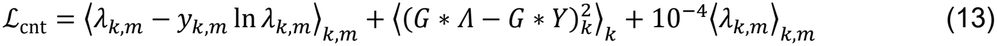

and the within-frame head with a class-weighted binary cross-entropy against a soft target *q*, the true spikes convolved with a Gaussian ĝ of 3 ms scaled to a peak of 1,

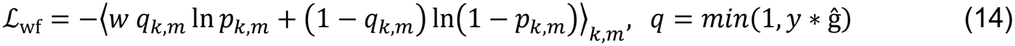

where *w* is the ratio of negative to positive sub-bins. The total loss was

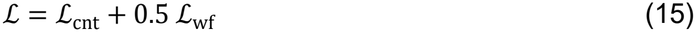

Both stages used AdamW^65^ with weight decay 10^−4^, gradient clipping at 1, batch size 32 and *S* = 100,000 steps, with a linear warm-up over *s*_*w*_ steps followed by cosine decay^66^ to 2% of the peak learning rate η_max_,

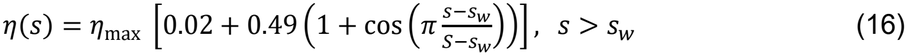

The peak learning rate was 3 × 10^−4^ with 4,000 warm-up steps in the first stage and 7 × 10^−5^ with 500 warm-up steps in the second. Windows were drawn with a stride of half a window, and the final checkpoint was used. Three seeds were trained for each indicator and band; at inference each window passes through all three, and the outputs are averaged after their output nonlinearities,

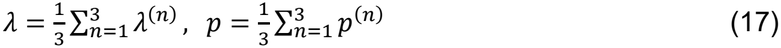

Overlapping windows (stride W/2) are combined by overlap-add normalized by coverage, and spikes are decoded once from the averaged outputs. Models for evaluation were trained once per cross-validation fold (five neuron-disjoint folds); deployment models were trained on all neurons. Training of all cross-validated and deployment models used about 1,800 GPU-hours on the University of Florida HiPerGator cluster (593 on NVIDIA B200 and 1,199 on NVIDIA RTX PRO 6000 Blackwell GPUs, as recorded by the job scheduler); scoring ran on CPUs. First-stage and high-band (40–120 Hz) training ran mainly on the B200 GPUs, on which they were about 3 and 4–7 times faster than on the RTX PRO 6000 GPUs, and the low and middle bands, which ran at similar speeds on both, mainly on the RTX PRO 6000 GPUs.

### Decoding spike times

Spike times are decoded at a timing tolerance τ chosen by the user (Extended Data Fig. 2), with one of two decoders,

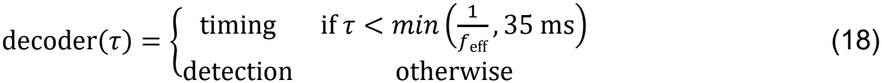

The timing decoder processes the recording in segments of at least 30 s. In each segment it places the number of spikes expected from the count head,

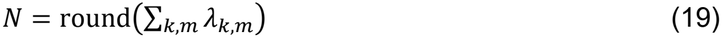

at the peaks of the within-frame output on the full 512-bin grid, after smoothing it with a Gaussian *G*_*w*_ of standard deviation

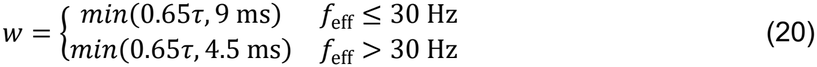

Spikes are placed greedily on the smoothed output *u* = *p* ∗ *G*_*w*_. At each step the largest remaining peak is taken and a copy of the kernel scaled to that peak is subtracted around it,

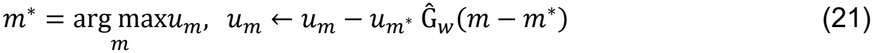

where 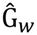 is *G*_*w*_ scaled to a peak of 1, until *N* spikes are placed or no positive value remains.

The detection decoder works on frame-level quantities, the expected count and the mean within-frame probability of each frame,

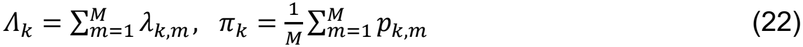

Frames with *Λ*_*k*_ > 0.15 *min* 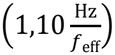 are active, and each run *e* of consecutive active frames is an event, which receives

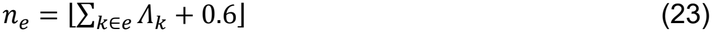

spikes, distributed over its frames by the largest-remainder method in proportion to ω_*k*_ = *Λ*_*k*_π_*k*_ (for pyramidal neurons at 10 Hz and below, 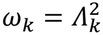). Within each frame a spike is placed by first choosing, among bins of *min* (25 ms, *max* (17.5 ms, 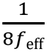)), the peak of the within-frame output pooled over the bin, and then the peak of the output smoothed by about 3 ms inside that bin; bins already used are excluded. Above about 57 Hz, where a pooling bin exceeds a frame, counts are allocated over groups of two or three frames. The smoothing-width rule (Eq. 20) and the switch between decoders (Eq. 18) were fitted by nested, neuron-disjoint cross-validation on the training folds over all seven indicators, frame rates of 1–120 Hz, all eight noise levels and tolerances from 1 to 25 ms and fractions of a frame; every fold selected the same rule, which held on the held-out folds at every noise level. Under photon-limited noise the count head over-counts (on held-out photon-noise recordings at 1–30 Hz, median counts of 4.0–10.4 times the truth at 0.5 detected photons per frame and 2.1–4.6 times at one photon, close to the truth from about five photons up), while correlation and spike timing are little affected. The software therefore estimates each neuron’s photon level from its own ΔF/F, from the slope of a straight line fitted to the variance of frame-to-frame differences against the mean in 8-frame blocks (at least 240 frames), and, when shot noise dominates the noise (at least half of the baseline variance) and the estimated level is below 10 photons per frame, divides the reported counts and rates by a factor read from an isotonic table of log photon level for the recording’s frame-rate range. The table was fitted out of fold on the photon-noise benchmark of the four jGCaMP indicators with the cross-validated models, and brings the median count at 0.5 photons per frame to 1.4–2.6 times the truth and at one photon to 1.3–2.2 times, leaving brighter recordings unchanged; it applies to the pyramidal models. Spike placement uses the uncorrected count, and every benchmark score reports the uncorrected output. Rates are reported per frame, *Λ*_*k*_, or on the sub-frame grid as spikes per second,

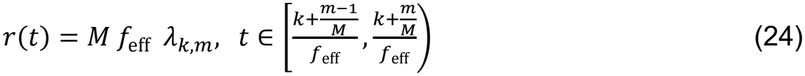

### Published methods

Every published method was run according to its authors’ recipe on the same traces. CASCADE^29^ and ENS2^30^ were retrained with their released code on the training neurons of each cross-validation fold, separately for each indicator^67^. For CASCADE (PyTorch release), one model was trained for each indicator, fold and cell of the benchmark grid (every frame rate of the benchmark, 1–160 Hz depending on the indicator’s native rate, each with the eight noise levels of that rate’s ladder), each trained at the exact noise level of its cell as the released recipe prescribes. Each model was an ensemble of five networks (Adagrad^68^, learning rate 0.05, batch 1,024, mean-squared-error loss on the ground-truth rate smoothed by 1.5 frames; windows of 64 frames with convolution kernels of 31, 19 and 5 frames at 15 Hz and above, and of 32 frames with kernels of 17, 9 and 3 frames below 15 Hz), trained for the number of epochs set by the released rule, min(20, 10⌊5 × 10^6/N⌋^) for N training windows; 3,840 models were trained for the pyramidal benchmark. Every test trace was predicted, without modification of the released prediction code, by the model of its own frame rate and noise level. For ENS2, one network (a single U-Net^69^, as released) was trained per indicator and fold on recordings resampled to its fixed 60 Hz input rate (Adam^70^, learning rate 10^−3^, batch 1,024, at most 5,000 steps with early stopping, mean squared error on a 25 ms-smoothed rate), with the noise augmentation described for ENS2 — white noise added to each training window, none if the recording was already noisier — extended to log-uniform levels between 0.1 and 100 so that it covered the noise range of the benchmark; test traces were resampled to 60 Hz with the released code, and the training and prediction code were verified to reproduce the released implementation exactly. OASIS^25^ was run with its original package and an AR(1) model, a per-trace decay estimated from the lag-1 autocorrelation (clipped to 0.1–0.999), the noise estimated from the standard deviation of frame differences and an L1 penalty of 1. Because OASIS returns a rate without spike times, it was scored only on rate-based measures (correlation, and the rate-based response measures of Fig. 5) and was not included in the spike-timing analyses. MLSpike^27^ (MATLAB R2023b) used fixed priors for amplitude, decay, rise and nonlinearity fitted on the training neurons of each fold, a drift parameter of 0.01 and the noise level from its own autosigma estimator. That estimator measures noise in the 3–20 Hz band of the power spectrum, which at frame rates below 9 Hz lies too far above the Nyquist frequency for the estimate to be made (the routine returns an error), so below 9 Hz the noise level came from MLSpike’s frame-difference estimator, an option of the same routine. On some low-noise jGCaMP7f and jGCaMP8s recordings at 40 Hz and above, MLSpike with these fixed priors returned near-constant firing of about one spike per frame; this is the output of its published recipe on these traces (a rerun reproduced it exactly) and was scored as returned. C-SPIKES^28^ was run as BiophysSMC, its particle-Gibbs sampler (200 iterations of 1,000 particles on epochs of about 16 s), with the authors’ published jGCaMP8 parameter set, on the three jGCaMP8 indicators. The sampler needs about 2 min per 16-s epoch even on the fastest hardware available to me in my lab, so all C-SPIKES inference except the speed benchmark (Fig. 4g) was run on NVIDIA B200 GPUs, the only hardware on which the benchmark could be completed in feasible time, using a GPU build of the released code whose output was verified to be byte-identical to that of the release.

ENS2 and C-SPIKES were scored from their own spike output. ENS2 resamples every recording to 60 Hz and places whole spikes on that grid, which for recordings below 60 Hz is finer than the frame, and these spikes scored higher than its discretized rate on every spike-time measure in 97–98% of benchmark cells. C-SPIKES was scored on its maximum a posteriori spike train, as in its own publication, and on its spike probability for correlation. For spike-time measures the rate output of CASCADE and MLSpike was linearly interpolated four-fold, which conserves the total spike mass, and discretized with a re-implementation of CASCADE’s divide-and-conquer discretizer (Gaussian of 1.5 frames), each spike placed at the center of its upsampled sample. This gives these methods sub-frame spike positions they would not otherwise have, and is the most favorable treatment of their output that I found. Ground-truth spikes were restricted to the interval imaged and covered by each method’s output.

### Metrics

Correlation was computed between the inferred rate *r* and the true spike train *y* after smoothing both with a Gaussian *G*_σ_,

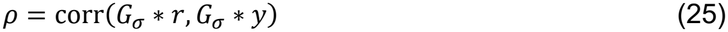

with σ = 25 ms unless stated. With a 25 ms kernel it was computed on a 2 ms grid, from SETSUNA’s 512-bin rate and from each published method’s frame-rate output linearly interpolated to that grid, because a kernel shorter than the frame interval has no effect on the frame grid; with a 200 ms kernel it was computed on the imaging-frame grid. Spike F1 was

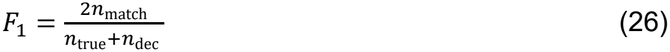

where *n*_match_ is the number of decoded spikes matched one to one to true spikes within the tolerance by a greedy matcher on sorted times, which attains the maximum number of matches for a symmetric tolerance. Timing error was the median absolute difference of matched pairs,

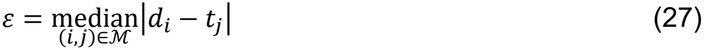

under a matching ℳ within 100 ms that first maximizes the number of matches and then minimizes their squared differences, with *d*_*i*_ the decoded and *t*_*j*_ the true spike times. Timing error is computed over each method’s own matched spikes, so it measures how precisely the matched spikes are placed, while F1 also counts missed and extra spikes.

The within-frame null redraws each decoded spike uniformly within the frame that contains it,

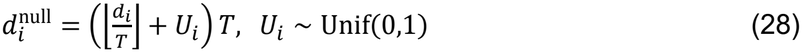

where 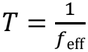 is the frame interval, 20 times; null matches are averaged over the redraws. The within-frame gain is

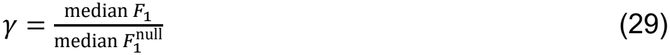

with medians over recordings. For Fig. 3b,c the tolerance was T/32 at the lowest noise level, and SETSUNA’s spikes were decoded with the decoder that the rule above selects for that tolerance; values are medians over indicator × frame-rate conditions at 3–30 Hz, with confidence intervals from 2,000 fold-stratified, paired bootstrap resamples of neurons. For Fig. 3e,f tolerances were T/2^k^ from one frame to 1/512 of a frame. For the phase-shuffled control, SETSUNA’s own within-frame positions were permuted among its spikes. Isolated spikes were those with no other true spike within max(2T, 100 ms), and bursts those with another spike within one frame; for spike contexts the gain was computed on recall. Figure 3g reports SETSUNA’s gain at each noise level, with neuron-bootstrap confidence intervals (2,000 resamples).

The frame-rate multiple (Fig. 3d) is the factor by which the better of CASCADE and ENS2 must raise its frame rate to reach SETSUNA’s score at the same per-frame noise. With *S*(*f, r*) the score at frame rate *f* and noise level *r*, the matching rate 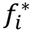 for indicator *i* solves

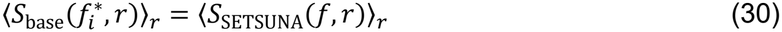

and the multiple is the geometric mean over the seven indicators,

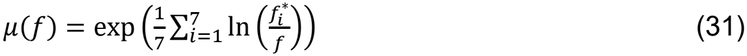

CASCADE and ENS2 were scored in every combination of indicator, frame rate and noise level, each score being the mean over folds of the per-fold median over recordings. For F1, each method was scored twice, on its own spike output (spikes from CASCADE’s released discretizer, ENS2’s own spike times) and on CASCADE’s discretizer applied to its four-fold upsampled rate, and the higher score was kept. In each combination, *S*_base_ is the higher of the two methods’ scores. This score was interpolated on log frame rate at each noise level (frame rates up to 60 Hz, 30 Hz for jRGECO1a) and averaged over noise levels, and the multiples were combined across the seven indicators by their geometric mean. If neither method reached SETSUNA’s score even at the highest frame rate available, the matching rate was set to that frame rate, so the indicator’s multiple is a lower bound on the true one. SETSUNA was scored at each tolerance with the decoder that the rule above selects. Confidence intervals resample folds (1,000 resamples).

For the benchmark (Fig. 4), each indicator × frame rate × noise level cell was scored as the mean over folds of the per-fold median over held-out recordings. SETSUNA’s frame-rate band for each cell was the one the released software selects for that frame rate (Supplementary Table 2), so the benchmark scores exactly what users run. Headline leads (Fig. 4a) average over cells at 1–30 Hz with ν ≤ 30, the range of noise levels at which spikes can be detected, first over the noise levels of each frame rate and then over frame rates, so that every frame rate carries equal weight (because ν grows as the frame rate falls, fewer noise levels satisfy ν ≤ 30 at low frame rates); the ‘strongest published method’ for each indicator and measure was the one with the smallest lead among CASCADE, ENS2, OASIS, MLSpike and C-SPIKES. SETSUNA’s F1 at each tolerance used the decoder that the released software selects for that tolerance and frame rate, and its timing error the decoder selected for 5 ms; published methods used the spikes described above (ENS2 and C-SPIKES their own, CASCADE and MLSpike upsampled). The fold ratio quoted for F1 within 5 ms is SETSUNA’s frame-rate-balanced F1 divided by that of the strongest published method over the same cells. Figure 4c–f show means with s.e.m. across the five folds (frame rate, Gaussian noise) and 95% neuron-bootstrap confidence intervals (photon noise). In the photon-noise arm, photon shot noise was simulated at 0.5, 1, 2, 5, 15 and 50 detected photons per frame, applied to the somatic and neuropil fluorescence before neuropil subtraction, at 1–30 Hz, on the recordings scored for every method.

Spike counts (Extended Data Fig. 8) were compared on each method’s own output, SETSUNA’s count (the count head summed over the whole recording and rounded, at least one spike, as in Eq. 19 but without segmenting; without the calibration above), the spikes of CASCADE’s released discretizer, the spike trains of ENS2 and MLSpike and the maximum a posteriori spike train of C-SPIKES, each counted over the frames the method covers. For each cell of the grid the count ratio was

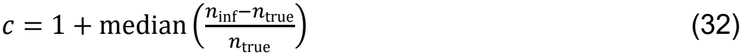

with the median over held-out recordings, averaged over folds; curves are geometric means over cells common to SETSUNA, CASCADE and ENS2 (88 cells per indicator, 64 for jRGECO1a). With *c*_*r*_ the ratio at noise level *r*, the range over the noise ladder and the typical miscount are

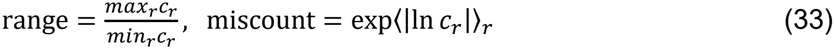

Summaries are medians over the seven indicators. Grid cells in which MLSpike or C-SPIKES returned no spikes were kept at 0.01× rather than excluded. Methods were compared by two-sided Wilcoxon signed-rank tests on log values over indicator × fold pairs (35 pairs; 15 for C-SPIKES).

### Visual responses

GENIE recordings with drifting gratings (2 s, eight directions)^40,41^ were scored on the benchmark’s held-out test traces at the lowest noise level, each by models never trained on that neuron. Responses were computed at each neuron’s preferred direction (the direction with the most ground-truth spikes 0.1–2.1 s after onset) for the 72 neurons with a clear evoked response (peak ground-truth rate in the first 0.5 s, in 25 ms bins, at least 5 spikes s−1 above the pre-stimulus mean), identically for every method and for the ground truth. Rate-based measures used each method’s rate output (for SETSUNA, its 512-bin rate); timing and event measures used spike times (for SETSUNA, its detection decoder; for ENS2 and C-SPIKES, their own spike output; for CASCADE and MLSpike, the discretized rate described under Published methods). OASIS and ΔF/F, which return no spike times, enter only the rate-based measures.

Shape is the correlation between a method’s trial-averaged response and that of the ground truth, both on a 1 ms grid smoothed with a 10 ms Gaussian; trial-to-trial variation is the correlation of single-trial deviations from the mean response in 50 ms bins. For the single-trial measures, a trial was responding when the ground truth had at least one spike in the first 0.5 s after onset and silent otherwise. Response detection is d′ between responding and silent trials, from the fractions of each in which the method placed at least one spike in the same window, pooled over neurons (fractions clipped to [0.5/n, 1 − 0.5/n]). Latency tracking is the Spearman correlation between the method’s and the ground truth’s first-spike latency across responding trials in which the method also placed a spike (neurons with at least five such trials). Single-trial onset is, for each neuron, the median absolute error of the first spike over trials in which both SETSUNA and the compared method placed one (at least three), SETSUNA minus the method.

Response properties (Fig. 5c) were computed on the 52 jGCaMP8 neurons with a pre-stimulus rate of at least 0.5 spikes s−1, for which a decrease in firing can be measured. The tuning curve is the mean evoked response in each direction (0.1–2.1 s, minus each trial’s own level from −0.5 to 0 s), and tuning-curve correlation the Pearson correlation of a method’s curve with that of the ground truth. Each neuron and direction was labeled from the ground-truth spikes as excited or suppressed (Welch’s t-test of the response, 0.5–2.0 s, against the pre-stimulus baseline, −1.5 to 0 s, P < 0.01) or unmodulated (P > 0.2), giving 32 excited, 157 suppressed and 125 unmodulated cases of 412 (the other 98 fell between the two thresholds). Detection is the area under the receiver operating characteristic curve separating excited (or suppressed) from unmodulated cases by the same t statistic computed from the method’s output; for excitation, excited cases were resampled to match the response strengths of the suppressed cases. Size is the Spearman correlation between the method’s and the ground truth’s fractional change in rate over excited (or suppressed) cases; ranks are used because the change is bounded at −1 for decreases.

### Cell types and missing ground truth

Interneuron and spinal populations (Fig. 6a,b and Extended Data Fig. 9) were evaluated with the same five-fold, neuron-disjoint cross-validation as pyramidal neurons (PV GCaMP6f 17 neurons, PV/FS jGCaMP8s 9, SST 17, VIP 11, spinal excitatory 21, spinal inhibitory 23). The GCaMP6f PV neurons were recorded in PV-Cre × Rosa-CAG-LSL-tdTomato mice expressing GCaMP6f from a pan-neuronal AAV, and were identified by their tdTomato fluorescence (in these mice, more than 90% of tdTomato-positive neurons were PV-immunopositive)^29,53^; in the jGCaMP7f and jGCaMP8 recordings of Zhang et al.^41^, interneurons were identified as fast-spiking and parvalbumin expression was not assessed, so these are referred to as PV/FS. In the cell-type-held-out block of Fig. 6b, PV GCaMP6f and PV/FS jGCaMP8s neurons are pooled into one PV/FS row. Each neuron is scored by its own indicator’s models and each published method by its own counterpart for that indicator, the cells of both indicators enter one frame-rate-balanced mean, and the bootstrap resamples neurons within each indicator’s folds; the two indicators are shown separately in Extended Data Fig. 9. With ground truth for the recorded cell type and indicator (Fig. 6a), the interneuron models were trained on pyramidal, PV, SST and VIP neurons at both stages, holding out only the test fold of the target population, with one model family per population; the spinal models were trained on all pyramidal neurons and both spinal populations, with one model family per spinal population holding out only the test fold of that population. Three forms of missing ground truth were tested (Fig. 6b). With the indicator withheld, SETSUNA was trained on the same data minus every neuron of the target indicator, and the indicator was presented as unknown. For pyramidal neurons, because the second stage then fine-tuned each frame-rate band on the recordings of all remaining indicators, whose native frame rates differ, a recording was used at one of the band’s frame rates only if its native rate was at least 0.8 times that rate, so that slowly sampled recordings did not enter a band below its range; the released pyramidal models for indicators without ground truth were trained the same way. With the cell type withheld, SETSUNA was trained on all cell types except the target, and the cell type was presented as unknown. With both withheld, every neuron of the target indicator was also removed, and both were presented as unknown. The populations entering each family are shown in Extended Data Fig. 3.

Published methods were trained under the same constraints wherever their recipes allow. With ground truth, CASCADE was trained with its released code from scratch on the target population and by its released transfer-learning procedure (fine-tuning the output layers of a pretrained model) on the target population or on pooled interneuron populations, and for spinal neurons as in the CASCADE spinal-cord recipe; ENS2 was trained on the target or pooled populations; MLSpike used its published priors or priors fitted on the training neurons; OASIS required no training (correlation only); C-SPIKES was run on PV/FS jGCaMP8s, the one population recorded with a jGCaMP8 indicator. Without ground truth for the indicator, CASCADE and ENS2 were trained on exactly the recordings that SETSUNA was trained on; without ground truth for the cell type, on the target indicator’s recordings from every other cell type (for PV/FS jGCaMP8s these are pyramidal recordings only, so their pyramidal models served), and MLSpike used priors fitted on the same neurons; without ground truth for both, CASCADE and ENS2 were trained on exactly the recordings that SETSUNA was trained on, and MLSpike used priors fitted on the same neurons. For each published method, the arm (training set and variant) with the best mean score over the grid cells shared with SETSUNA was reported, which favors the published methods. Measures were correlation with a 200 ms kernel (frame grid, as in Fig. 4) and a 25 ms kernel (2 ms grid), F1 within 5 and 10 ms and timing error, at 1–30 Hz and ν ≤ 30, each cell scored as the mean over folds of the per-fold median over recordings and the cells averaged with equal weight per frame rate, as for Fig. 4a. Differences were tested with 2,000 paired bootstrap resamples of neurons within folds; a lead is a 95% confidence interval above zero and a tie an interval that spans zero. The cost of missing ground truth (Fig. 6b and Extended Data Fig. 9a) is the score without it minus the score with it on the same neurons, with the same bootstrap.

### Connectivity

I used the 15 two-photon scans of the MICrONS volume (one mouse; GCaMP6s; 6.3 Hz for 12 scans, 8.6 Hz for two and 9.6 Hz for one; 5,507–12,675 imaged units per scan) and the public electron-microscopy tables (minnie65_public, with manual functional co-registration and automated synapse detection). For neurons co-registered within the same scan, a pair was ‘connected’ if the electron-microscopy reconstruction contained at least one synapse between them in either direction (91% of connected pairs had a single synapse); for each connected pair three unconnected pairs (no synapse in either direction) were sampled from the same scan, and both classes were restricted to somata within 300 µm of each other; after removing pairs without fluorescence traces or repeated across scans, the scored set comprised 17,036 pairs (3,921 connected; 218–351 connected pairs and 3.0–3.7 unconnected pairs per connected pair in each scan). Inter-somatic distance was not given to any classifier, so that the analyses ask what each method’s activity carries rather than what anatomy does, and pair features were symmetrized so that the direction of the synapse could not be read from the ordering of the pair.

Every method processed every imaged unit of each scan from the released fluorescence. SETSUNA used its GCaMP6s deployment models of the middle frame-rate band, and for this analysis its activity was the per-frame sum of the within-frame output (the package’s default rate is read from the count head; Extended Data Fig. 1); CASCADE was trained with its released code on all GCaMP6s ground truth (79 neurons) at each scan’s exact frame rate and noise levels and applied as released; ENS2 used a network trained with its released recipe on all GCaMP6s ground truth (79 neurons), applied as released to each trace resampled to 60 Hz; OASIS was run as in the benchmark; and ΔF/F was the released trace. For Fig. 6d, each method’s activity was high-pass filtered (subtraction of a 10 s moving average) and z-scored, and each pair was described by 26 features computed identically for every method. Fourteen were population-coupling features computed from the correlation matrix *R* of the whole imaged population of *U* units. With κ_*i*_(*j*) the rank of *j* among the correlation partners of *i, S*_*K*_(*i*) the *K* partners most correlated with *i*, and ⟨*z*⟩ the population mean of the z-scored activity, they were the mutual rank and each rank separately,

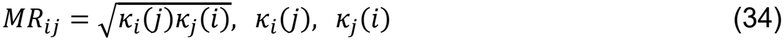

the overlap of the two neurons’ most correlated partners for *K* = 10,25,50 and 200,

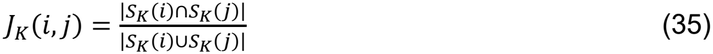

each neuron’s mean absolute correlation with the population and its correlation with the population mean, and their products,

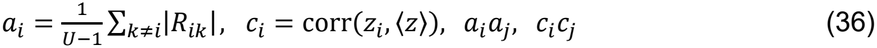

and the pair’s correlation in excess of that predicted by their population couplings, *R*_*ij*_ − *c*_*i*_*c*_*j*_. Twelve were the pair’s correlation, mutual rank, overlap of 25 most correlated partners and product of mean absolute correlations within each of three frequency bands (0.01–0.05, 0.05– 0.3 and 0.3–1.5 Hz). A gradient-boosted tree classifier (scikit-learn^71^ HistGradientBoostingClassifier; 200 iterations, learning rate 0.06, maximum depth 4, L2 regularization 1) was trained with leave-one-scan-out cross-validation, with identical folds for every method, and scored by the area under the receiver-operating-characteristic curve within each held-out scan σ; the summary is the mean over the 15 scans,

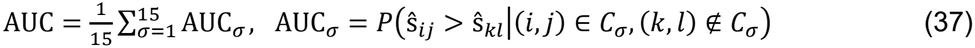

where ŝ is the classifier’s held-out score and *C*_σ_ the connected pairs of scan σ, with 95% confidence intervals from 2,000 bootstrap resamples of scans; methods were compared by two-sided Wilcoxon signed-rank tests on the per-scan differences (Fig. 6d,e).

For Fig. 6e, a decoder was trained end to end on each method’s activity, with the same pairs and leave-one-scan-out folds. The decoder treats the imaged population as a set. For each unit *k* it forms a token from the correlations of the pair’s two neurons with *k* and their z-scores within each neuron’s correlation profile, passes it through a two-layer perceptron *ϕ* (32 units, GELU^72^) in both orders of the pair, pools over units by mean and maximum and combines the result with the pair’s own correlation in an output network *ψ*,

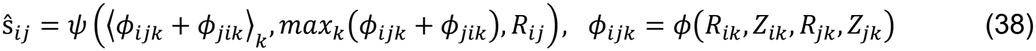

which is symmetric in the order of the pair by construction. It was trained for eight epochs with AdamW (learning rate 10^−3^, weight decay 10^−4^, batch 192) on a class-weighted binary cross-entropy, with probabilities averaged over three seeds, and scored as in Fig. 6d.

### Context representation

To examine how SETSUNA represents the context it is given, the released all-cell-type models of the middle frame-rate band (three seeds) were run on ten jGCaMP8s pyramidal recordings resampled to five frame rates (8–60 Hz) at four noise levels, with each of the 13 indicator labels and six cell-type labels applied to every trace, so that only the context differed between runs.

The hidden state (the gate-weighted mixture of the final-layer outputs of the two branches, 24 dimensions) was averaged in 50-ms bins aligned to the nearest spike, and the resting state of each run (0.3 to 0.1 s before a spike) was analyzed by demixed subspace PCA (dsPCA)^15^, which regresses each hidden unit on the context variables (log frame rate, log noise level, and indicator and cell type as categories) and returns a coding axis for each. Frame rate and noise level are shown in oblique coordinates on their two coding axes, and indicators and cell types as principal components of their mean states within the subspace spanned by their coding axes, so that no kinetic or cell-type property entered either map. Every displayed position was cross-validated by fitting the axes and maps without one neuron and placing that neuron (ten folds), and the maps of the three seeds were aligned by rotation and reflection before averaging. In Fig. 2b, the directions within the plane of the first two indicator components that best predict log decay time and log ΔF/F per spike were found by least-squares regression of each property on the 13 indicator positions. In Fig. 2c, each indicator was placed along directions fitted to the other twelve, and the rank correlation between these positions and the property was tested by repeating the whole leave-one-out procedure on permuted property values (20,000 permutations, one-sided, since a fitted direction predicts a positive relation). Placed this way, the indicators were ordered by decay time (Spearman’s ρ = 0.82, P = 0.002) and by ΔF/F per spike (ρ = 0.85, P = 0.001), although the two properties are correlated across the available indicators (r = −0.57). Unlabeled indicators and cell types were represented as at deployment, by a zero embedding. Eight PV/FS jGCaMP8s recordings analyzed the same way gave the same coding axes.

### Speed

All methods were timed on the same workstation (NVIDIA RTX 5090 GPU, driver 581.80; Intel Core Ultra 9 285K CPU, 24 cores; PyTorch 2.11 with CUDA 12.8). The test data were a 62.6-min session of the DANDI 002015 mesoscope dataset^60^ (3,159 regions of interest, eight planes, 10.74 Hz); raw and neuropil fluorescence were resampled to exactly 5, 10, 20 and 30 Hz, cropped to 1 h and tiled to 10,000 neurons, copy k being circularly shifted by 997 k frames so that no two copies were identical, and durations of 7.5, 15, 30, 45 and 60 min were prefixes of the hour. SETSUNA was timed end to end, from fluorescence through ΔF/F, noise estimation, the network and spike decoding to written output files (jGCaMP8s models, pyramidal conditioning, timing decoder at a 5 ms tolerance, batches of 512 windows, 32-bit floating point), and separately for its rate output alone. Times were measured with a wall-clock timer bracketed by GPU synchronization after an untimed warm-up, in two repeats per point (one for the longest runs); hour-long values are the medians of the full-hour runs. Published methods were timed from ΔF/F. CASCADE (PyTorch release, released jGCaMP8 excitatory models for each frame rate) was timed for its rate output alone and with its released discrete-spike inference applied to that rate, which returns spike times; ENS2 (released code and excitatory model) processed one neuron at a time on the GPU; OASIS (oasis-deconv 0.3.2, default AR(1) settings) ran on all 10,000 neurons in one process and in 24 parallel processes; MLSpike (MATLAB R2025b, jGCaMP8s priors) ran in one process and in 24 parallel processes (12 at 20 and 30 Hz, where 24 ran out of memory); and C-SPIKES ran its particle-Gibbs sampler (200 iterations of 1,000 particles per 16 s window). CASCADE, ENS2, MLSpike and C-SPIKES were timed on subsets of 400, 100, 4–24 and 3 neurons respectively and scaled linearly to 10,000 neurons.

SETSUNA’s inference engine was optimized for throughput without changing its output; each step below was verified to leave every rate and spike time identical. A network of 101,041 parameters is limited less by arithmetic than by the overhead of launching many small GPU operations, so each neuron’s forward pass over all of its windows is captured once per frame-rate geometry as a CUDA graph and replayed. Overlapping windows are combined by a vectorized overlap-add, and a fused custom kernel writes the count and within-frame streams on the 512-bin grid directly. The timing decoder’s greedy peak search, which places spikes one at a time and subtracts a template after each, runs as a custom GPU kernel that keeps per-block peak maxima and lists of candidate runs (selected with warp-level ballots and a two-level search over 256-thread blocks), and it decodes 30-s segments of several neurons in a single launch. Per-neuron host synchronizations and host-to-device copies were removed, per-neuron statistics are computed in blocks, the rate summary uses an exact radix selection, and the detection decoder and noise calibration run on worker threads concurrently with the GPU.

### Statistics and reproducibility

All evaluations used held-out neurons from five neuron-disjoint cross-validation folds (the neurons of each indicator assigned to folds by a random permutation with a fixed seed), and every comparison between methods was paired on the same recordings. Unless stated otherwise, 95% confidence intervals are percentile intervals from 2,000 bootstrap resamples^73^ of neurons drawn within folds, applied jointly to all methods so that differences are paired; for the benchmark headline (Fig. 4a,b), two-sided P values were computed from the bootstrap distribution and controlled for false discovery (Benjamini–Hochberg^74^, q = 0.05) within each family of indicator, measure and comparison method, and the figures show unadjusted intervals. For the visual responses (Fig. 5), confidence intervals and paired comparisons resample neurons without stratification by fold (2,000 resamples), every method on the same resampled neurons, and SETSUNA is compared with each published method by the two-sided bootstrap P value of the paired difference. Other exceptions, stated in the legends, are the frame-rate multiple (bootstrap over folds), connectivity (bootstrap over scans; Wilcoxon signed-rank tests over the 15 scans) and the count calibration (Wilcoxon signed-rank tests over indicator × fold pairs). Models were trained with Python 3.11.15, PyTorch^75^ 2.11.0 (CUDA 12.8), NumPy 2.4.6, SciPy 1.17.1 and scikit-learn 1.9.0; analyses used Python 3.11 with NumPy 1.23.5, SciPy 1.11.4, PyTorch 2.3.1 and Matplotlib 3.8.0; MLSpike was run in MATLAB R2023b (R2025b for the speed benchmark). Published methods were run with the released code of CASCADE (PyTorch release, github.com/PTRRupprecht/CascadeTorch, commit bfa13ad, 11 February 2026), ENS2 (github.com/TinLab/ENS2, commit b61f8de, 31 March 2023), OASIS 0.2.0 (github.com/j-friedrich/OASIS, commit 8362fe5, 6 January 2025; oasis-deconv 0.3.2, released 15 July 2026, in the speed benchmark), MLSpike (github.com/MLspike/spikes, commit 32fb84e, with its dependency github.com/MLspike/brick, commit f2fd075, both 9 April 2020) and C-SPIKES (github.com/gerardjb/C-SPIKES, commit 902e92b, 15 June 2026). Claude (Anthropic) was used for coding assistance.

## Data availability

The ground-truth recordings analyzed here are publicly available from the CASCADE ground-truth collection^29^ (https://github.com/HelmchenLabSoftware/Cascade), from figshare^76^ (https://doi.org/10.6084/m9.figshare.12792587) and from the Allen Brain Observatory^50^ (https://portal.brain-map.org/explore/circuits/oephys), and the MICrONS^47,77^ and mesoscope^60^ data from DANDI (DANDI:000402 and DANDI:002015).

## Code availability

SETSUNA, the software and its trained models^78^, is available at https://github.com/ryhattori/setsuna (GNU General Public License v3.0 or later). The analysis code that produced every figure and statistic^79^ is deposited at Zenodo and, for peer review, is provided with the submission.

## Acknowledgements

This research was supported by the National Institutes of Health (NIH Director’s New Innovator Award, DP2EY038812) and the Simons Foundation (SFARI Bridge to Independence Award). I acknowledge University of Florida Research Computing for providing computational resources and support that have contributed to the research results reported in this publication. I thank the authors of the ground-truth, MICrONS and mesoscope datasets for making their data publicly available.

## Author contributions

R.H. conceived the study, developed the method, performed the analyses and wrote the paper.

## Extended Data

**Extended Data Fig. 1.**
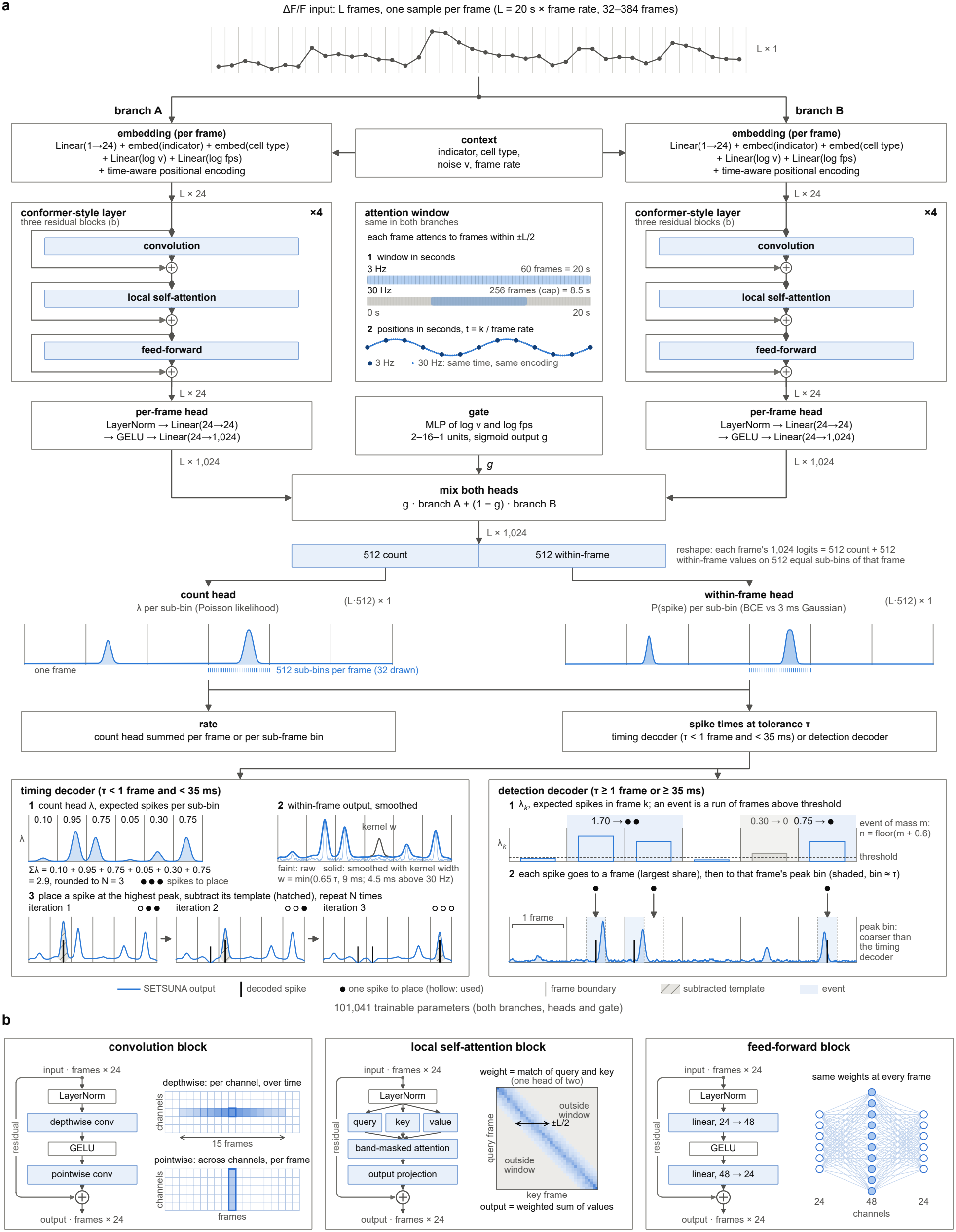
SETSUNA’s compact network (101,041 parameters), layer by layer. **a**, A window of L frames of ΔF/F (one sample per frame; L = 20 s × frame rate, 32–384 frames) enters two branches with identical structure. Each branch projects the sample to 24 channels and adds learned embeddings of the indicator, the cell type, the noise level ν and the achieved frame rate together with a positional encoding of each frame’s time in seconds. It then applies four conformer-style layers of three residual blocks (b), in which each frame attends to the frames within ±L/2 of it. The two branches differ only in their learned weights. A per-frame head (layer normalization, then 24 → 24 → 1,024) maps each frame’s 24 channels to 1,024 values. A gate g (log ν, log frame rate → 16 → 1, sigmoid) mixes the two branches’ outputs as g · A + (1 − g) · B; after training it weights branch A by 0.43 at 1 Hz rising to 0.84 at 120 Hz across the three frame-rate bands, and the noise level changes it by at most 0.05 over ν = 1–32 (median over indicators and seeds of the deployed models). Each frame’s 1,024 values are reshaped into 512 count-head and 512 within-frame-head values on 512 equal sub-bins of that frame (illustrated with six frames). The rate is read from the count head; spike times come from the timing or detection decoder depending on the tolerance (Methods). Bottom, the two spike-time decoders step by step (illustrative values). The timing decoder sets the number of spikes N from the count head, smooths the within-frame output with a Gaussian of width min(0.65 × tolerance, 9 ms; 4.5 ms above 30 Hz) and places the N spikes one at a time at its highest peaks. The detection decoder groups consecutive frames whose count mass exceeds a threshold into events, gives each event floor(mass + 0.6) spikes, splits them over the event’s frames and places each at its frame’s within-frame peak. Gray labels give tensor shapes. **b**, The three blocks of each layer, each starting with layer normalization^80^ and ending in a residual addition. The convolution block filters each channel over 15 frames (depthwise), applies GELU and then mixes the channels at each frame (pointwise). The self-attention block weights frames by the match of query and key in two heads (one shown), masked to ±L/2 frames, and returns the weighted sum of the values. The feed-forward block maps 24 → 48 → 24 channels with GELU, using the same weights at every frame.

**Extended Data Fig. 2.**
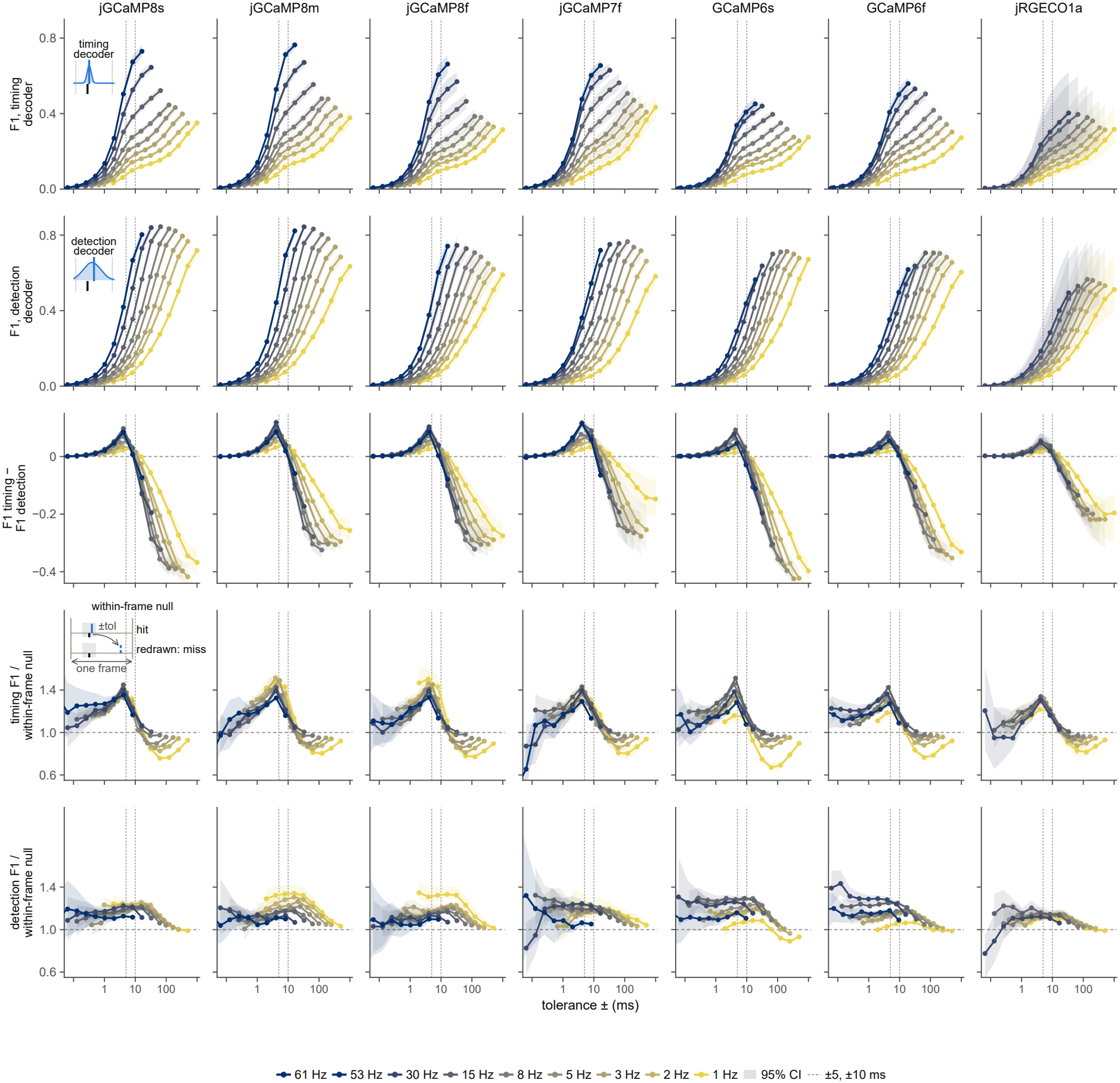
Matching the decoder to the timing tolerance maximizes spike detection. For each indicator and frame rate (lines), at the lowest noise level, F1 of the timing and detection decoders, their difference (above zero, timing decoder better) and each decoder’s gain over the within-frame null, against tolerance in milliseconds. Dashed lines, ±5 and ±10 ms. Shaded bands, 95% confidence intervals from a paired neuron bootstrap (2,000 resamples, neurons resampled within cross-validation folds); in the third row the interval is for the paired timing − detection difference. n = 35, 39, 28, 13, 30, 39 and 11 neurons (jGCaMP8s, jGCaMP8m, jGCaMP8f, jGCaMP7f, GCaMP6s, GCaMP6f, jRGECO1a), one recording per neuron (the one with the most isolated spikes), among neurons with at least 20 spikes and low native noise recorded at the dataset’s native frame rate; every difference whose interval excludes zero has P ≤ 0.048 (two-sided bootstrap). Insets (first column) sketch the quantities. The timing decoder places spikes at the peak of a narrow within-frame output; the detection decoder places one spike per detected event; the within-frame null (rows 4 and 5) redraws each decoded spike at a random time within its own frame, so a spike that fell within ± tolerance of the true spike (shaded) usually no longer does (black, ground truth; blue, SETSUNA; gray ticks, frame boundaries).

**Extended Data Fig. 3.**
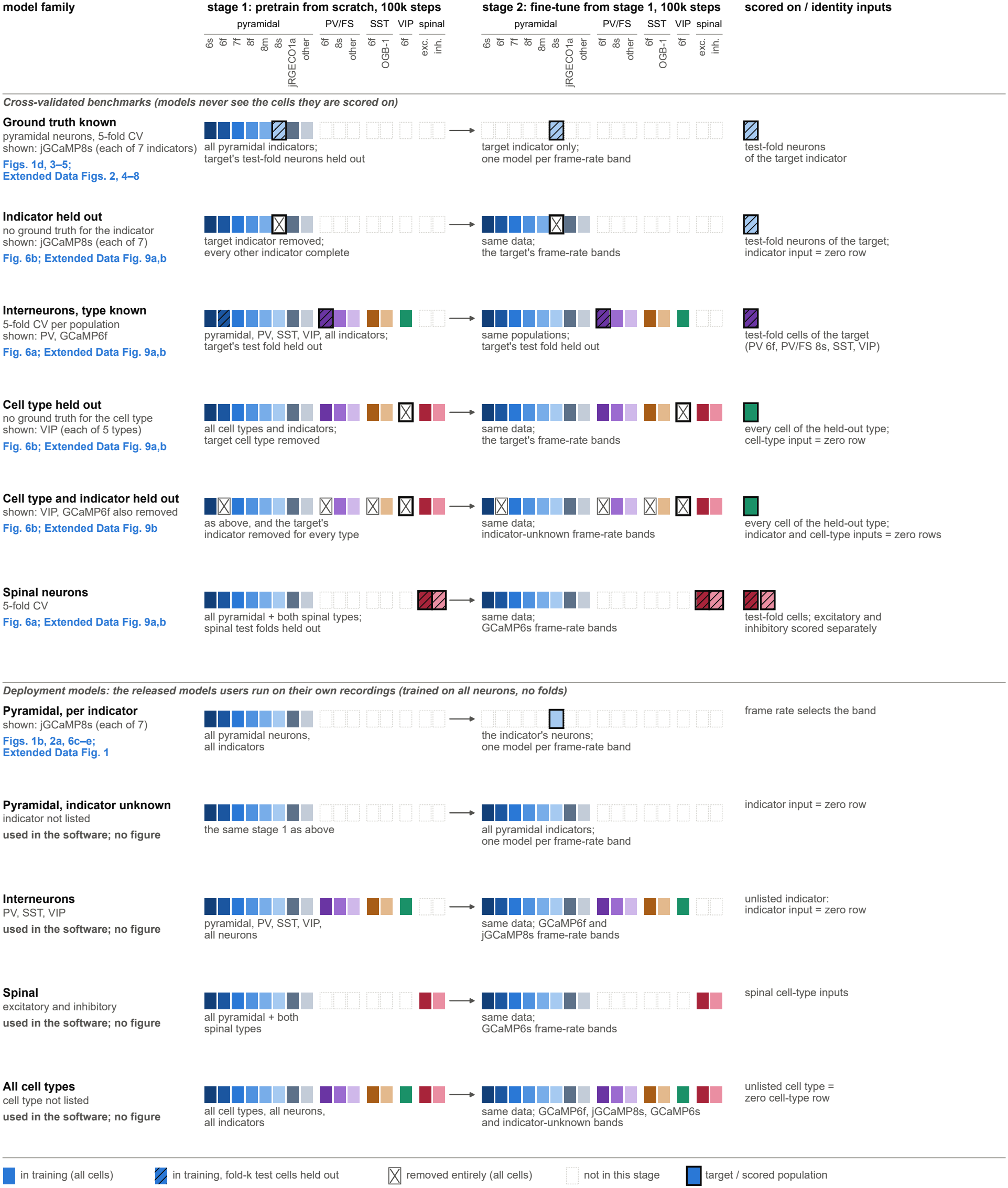
Two-stage training recipe of each SETSUNA model family. Each row shows the ground-truth populations (pyramidal neurons by indicator, PV, SST and VIP interneurons, spinal excitatory and inhibitory neurons) that enter stage 1 (pretraining from scratch) and stage 2 (fine-tuning from that stage 1). Hatched blocks are populations whose fold-k test neurons are held out; crossed blocks are removed entirely; the outlined block is the population scored. Cross-validated benchmarks never train on the neurons they are scored on. Models with ground truth for the target hold out only its test fold, and models with the indicator, the cell type or both held out never see them at either stage. Deployment models are the models released for users to run on their own recordings; they train on all neurons, and an unseen indicator or cell type is given an appended zero embedding row. Blue text under each family names the figures that show its results. Each stage is 100,000 steps; every family is trained with three seeds whose outputs are averaged, and at both stages photon shot noise is applied to half of the training windows, one in five of the remaining windows keeps the recording’s own noise without added noise, and the noise level given to the network is jittered (log-normal, s.d. 0.25). Pyramidal ‘other’ comprises OGB-1, Cal-520, GCaMP5k, R-CaMP1.07, jRCaMP1a and XCaMP-Gf; PV/FS ‘other’, OGB-1 and the jGCaMP7f, jGCaMP8f, jGCaMP8m and XCaMP-Gf interneuron recordings of Zhang et al.^41^

**Extended Data Fig. 4.**
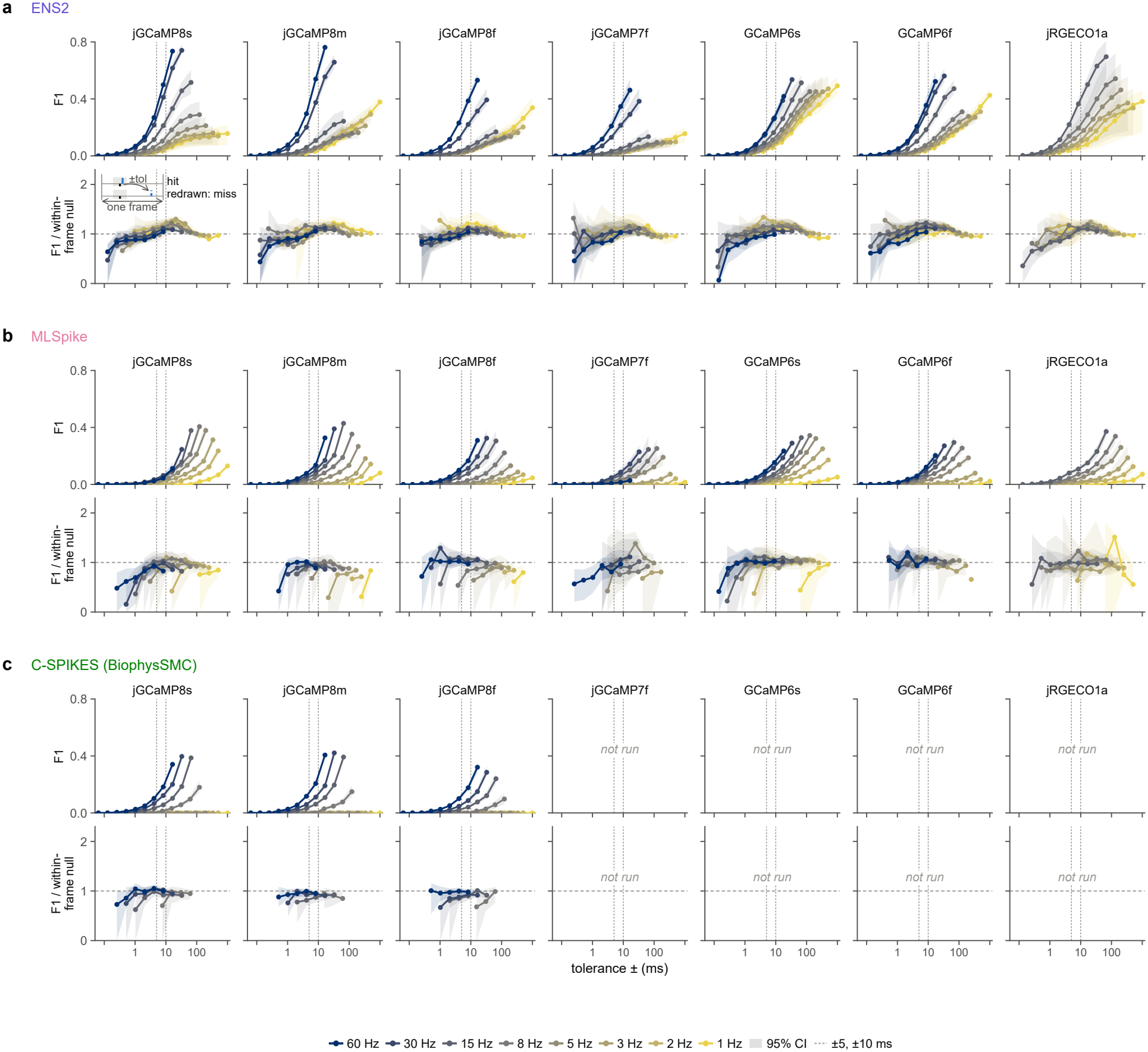
Published methods carry little spike timing within the frame. F1 and F1 relative to the within-frame null against tolerance for ENS2 (a; its own spike times), MLSpike (b; CASCADE’s discretizer applied to its four-fold upsampled rate) and C-SPIKES (c; its own spike output), one line per frame rate, at the lowest noise level; C-SPIKES was run on jGCaMP8 indicators only. OASIS returns a rate without spike times and is not shown. Points where the median F1 is zero are omitted. Shaded bands, 95% confidence intervals from a neuron bootstrap (2,000 resamples, neurons resampled within cross-validation folds). In the inset of a, the within-frame gain is the F1 of the decoded spikes divided by the F1 of the same spikes redrawn at random positions within their frames.

**Extended Data Fig. 5.**
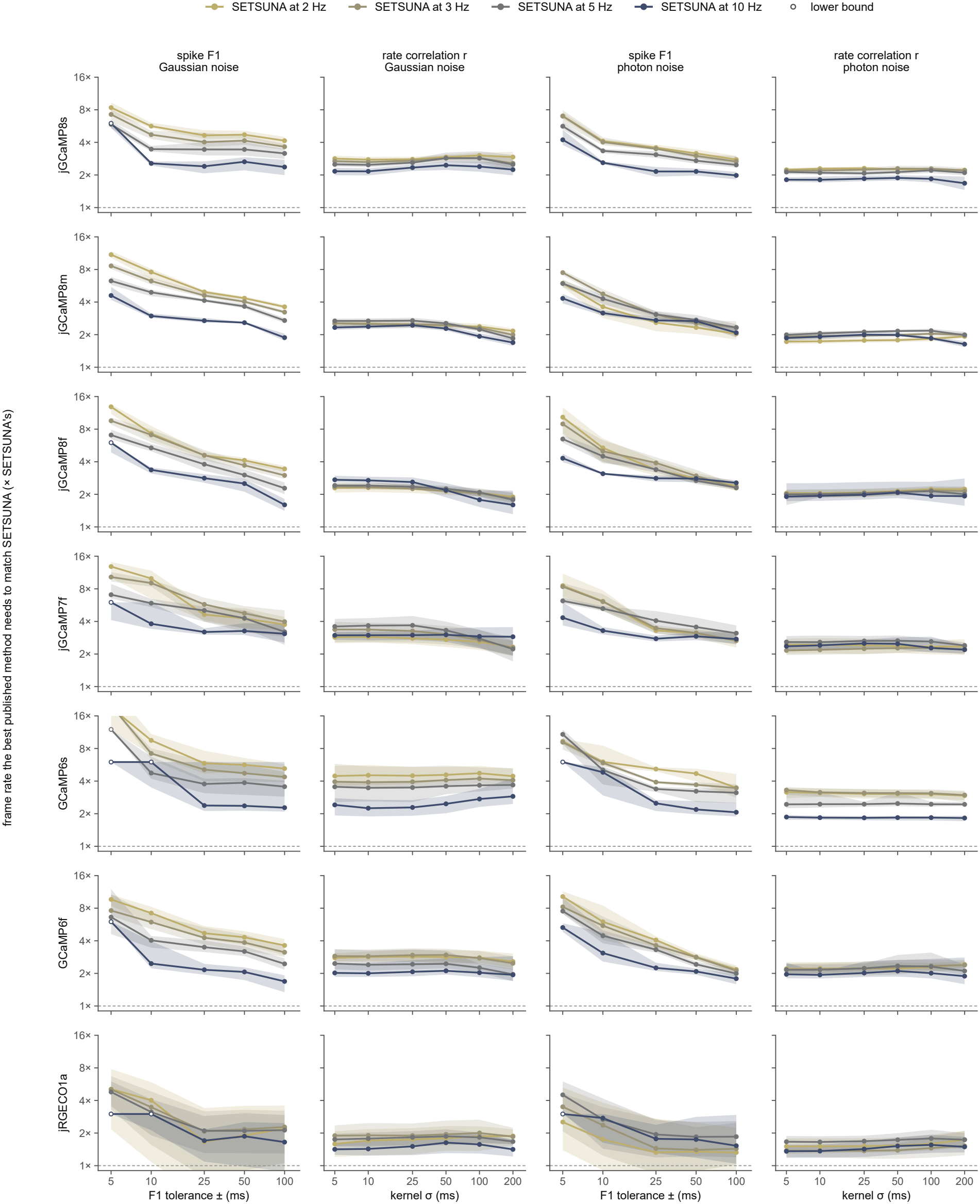
Frame-rate equivalence for each indicator. As Fig. 3d for each of the seven indicators (rows). Frame rate at which the better of CASCADE and ENS2 matches SETSUNA, as a multiple of SETSUNA’s frame rate, for SETSUNA imaging at 2, 3, 5 and 10 Hz (lines), against F1 tolerance and correlation kernel, under Gaussian noise (first and second columns) and photon shot noise (third and fourth columns). Open circles, lower bounds (the published method did not match SETSUNA even at the highest frame rate available, 60 Hz, or 30 Hz for jRGECO1a). Bands, 95% confidence intervals from a bootstrap over the five cross-validation folds (1,000 resamples). Dashed line, 1×. Figure 3d shows the geometric mean of these multiples over the seven indicators.

**Extended Data Fig. 6.**
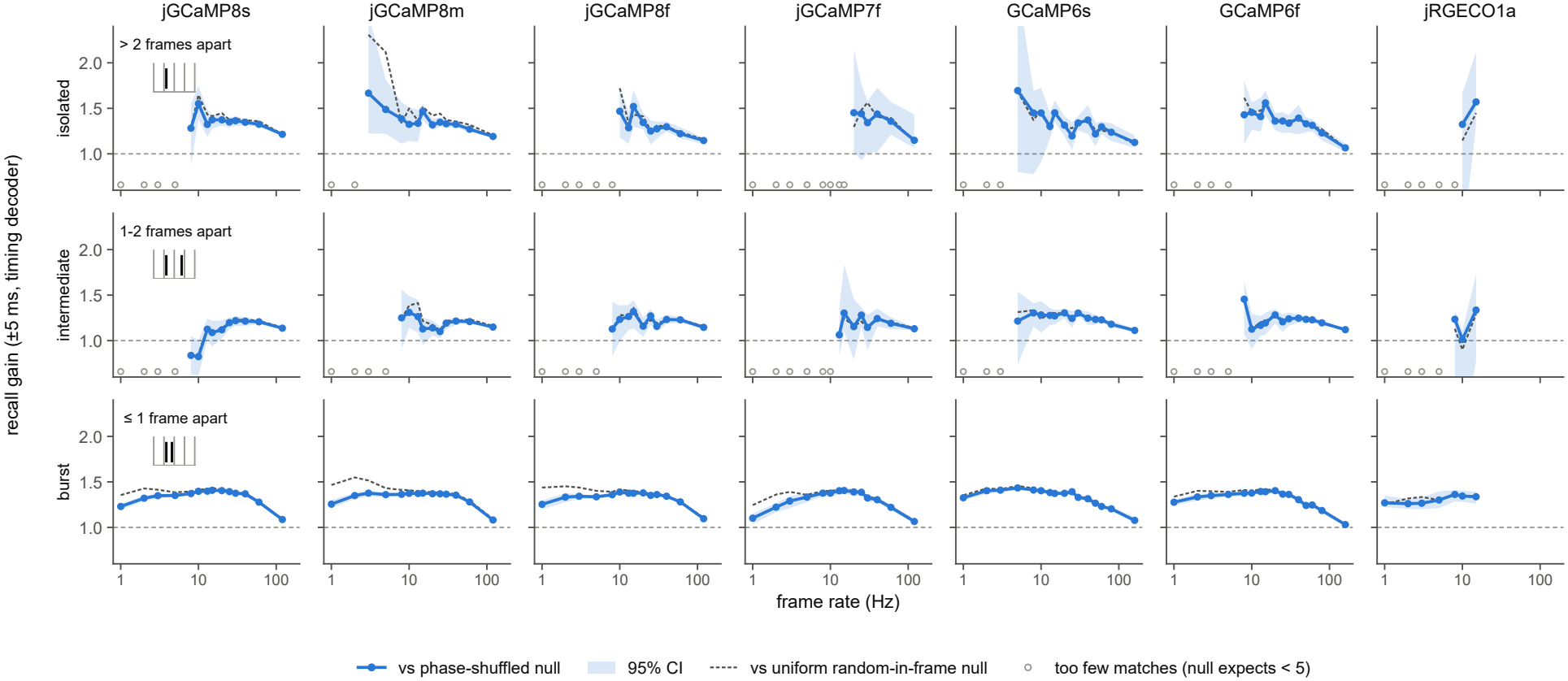
SETSUNA’s within-frame timing holds for isolated spikes as well as bursts. Within-frame recall gain of SETSUNA’s timing decoder at ±5 ms for isolated, intermediate and burst spikes (rows) for each indicator (columns) and frame rate (lowest noise level) against permutation of SETSUNA’s own within-frame positions (solid; shaded, 95% neuron-bootstrap confidence interval) and against random placement within the frame (dashed). Recall gain is used because precision cannot be assigned to a class of true spikes; both nulls keep the number of decoded spikes, so pooled over classes it equals the F1 gain. A point is shown only where both nulls expect at least five matches; open markers on the axis, too few matches. Against the permutation null, P < 0.05 at 204 of 225 shown points; against random placement, at 204 of 225 (two-sided bootstrap, 2,000 neuron resamples). Isolated, no other spike within max(2 frames, 100 ms); burst, another spike within one frame; intermediate, otherwise. Insets sketch each spike context (black, ground-truth spikes; gray ticks, frame boundaries).

**Extended Data Fig. 7.**
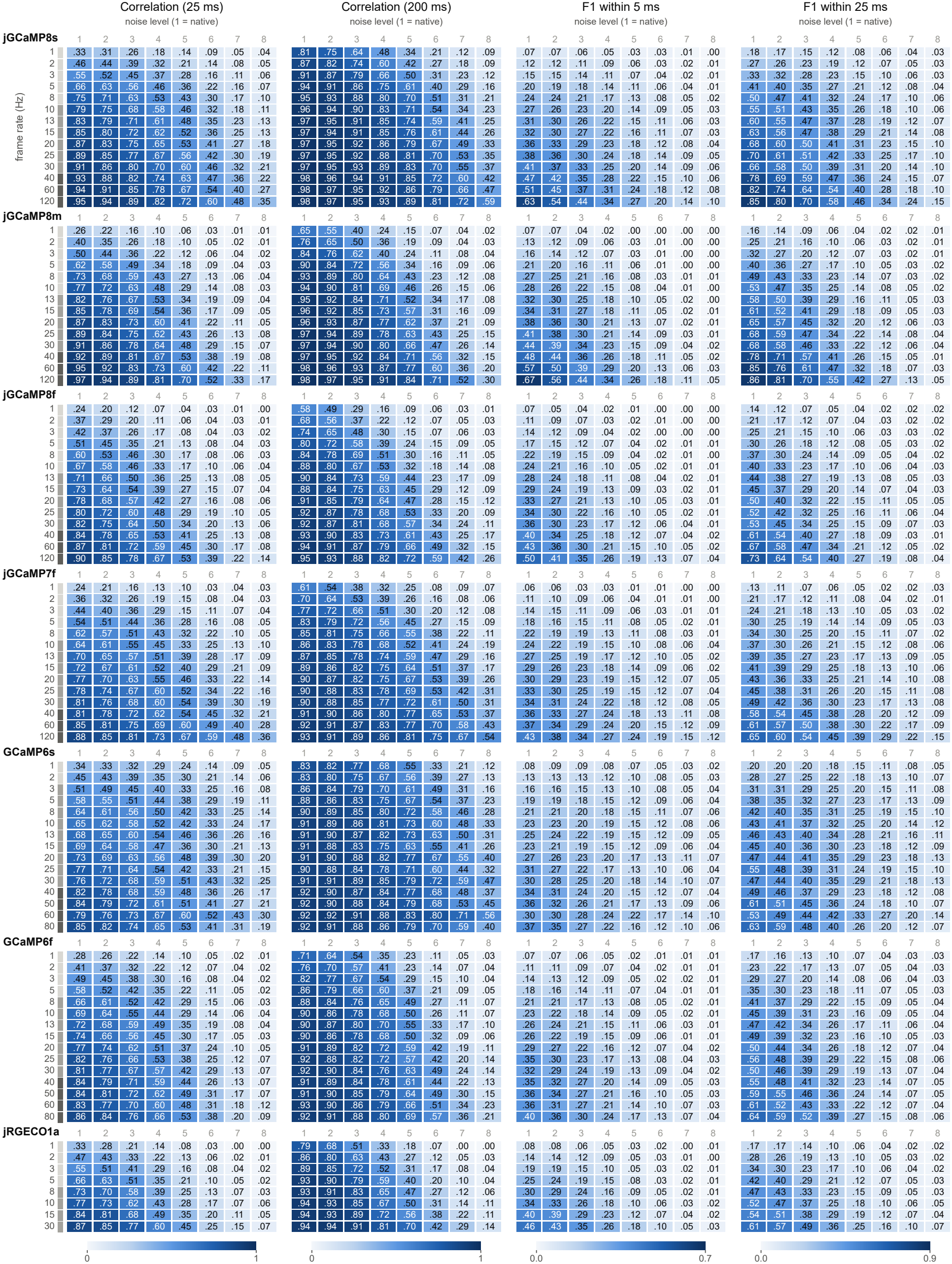
SETSUNA’s accuracy at every frame rate and noise level. For each indicator (blocks), correlation with the true spike train with a 25 ms kernel (computed on a 2 ms grid) and a 200 ms kernel (frame grid), and spike F1 within 5 and 25 ms, for every frame rate from 1 to 120 Hz at which the indicator’s ground truth can be decimated (rows) and every noise level of the benchmark ladder (columns 1–8; each level has the same per-frame noise at every frame rate, so the absolute noise level ν scales inversely with the square root of the frame rate). Each cell is the mean over the five cross-validation folds of the per-fold median over held-out recordings, each scored by the model trained without them for the frame-rate band that processes that frame rate (the band whose training grid contains it; gray strip, light to dark, low, middle and high band). Color follows the value within each measure.

**Extended Data Fig. 8.**
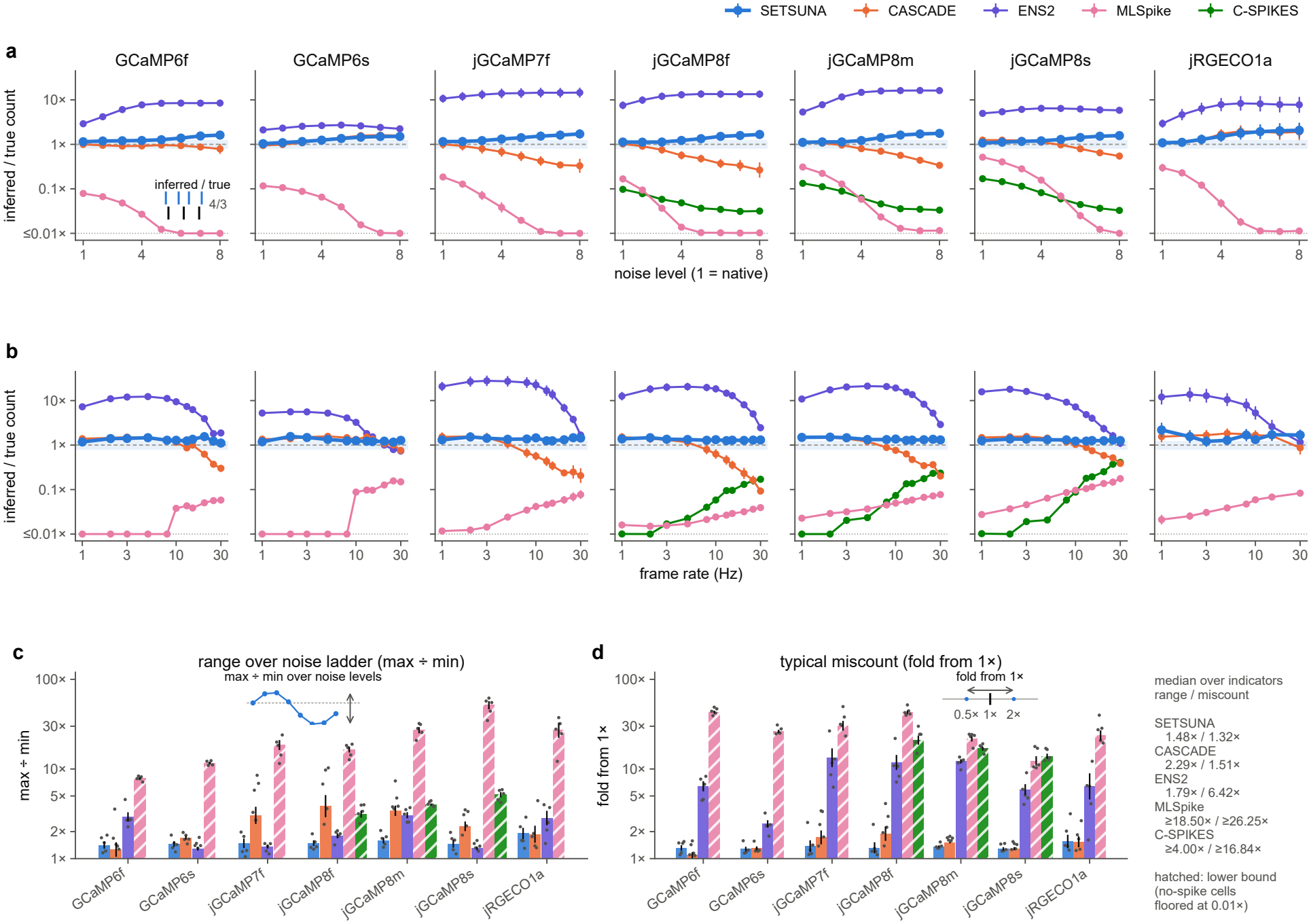
Spike counts across noise levels and frame rates. Ratio of inferred to true spike count for SETSUNA and the four published methods that report spikes, across seven indicators, each method counted from its own output, namely SETSUNA’s spike count (its count head summed over the recording and rounded), the spikes of CASCADE’s released discretizer, ENS2’s and MLSpike’s spike trains and C-SPIKES’s spike train (geometric mean over grid cells common to SETSUNA, CASCADE and ENS2; each cell is the median over held-out recordings of the ratio over the frames each method covers; shaded band, within 1.25-fold of the truth). C-SPIKES was run on jGCaMP8f, jGCaMP8m and jGCaMP8s. Cells in which the median recording received no spikes from MLSpike or C-SPIKES are kept at 0.01× (dotted line) rather than excluded, so their summaries are lower bounds (hatched bars). Error bars, s.e.m. across the five neuron-disjoint cross-validation folds. **a**, Against noise level (the eight levels of the noise ladder, level 1 being the recordings’ noise floor; frame rates 1–30 Hz). **b**, Against frame rate (all noise levels). **c**, Range of the count ratio over the noise ladder (maximum ÷ minimum). **d**, Typical miscount (geometric-mean fold distance from 1× over noise levels). Bars, pooled value; error bars, s.e.m. across folds; dots, individual folds. SETSUNA had the smaller range in 29 of 35 indicator × fold pairs against CASCADE (P = 9.7 × 10^−7^), 26 of 35 against ENS2 (P = 7.3 × 10^−4^), 35 of 35 against MLSpike (P = 5.8 × 10^−11^) and 15 of 15 against C-SPIKES (P = 6.1 × 10^−5^), and the smaller miscount in 22 of 35 against CASCADE (P = 0.036), 34 of 35 against ENS2 (P = 1.2 × 10^−10^), 35 of 35 against MLSpike (P = 5.8 × 10^−11^) and 15 of 15 against C-SPIKES (P = 6.1 × 10^−5^; two-sided Wilcoxon signed-rank tests on log values). SETSUNA counts are the count head without post-hoc calibration; its typical miscount was 1.32-fold (median over indicators), against 1.51-fold for CASCADE, 6.4-fold for ENS2 and at least 16.8-fold and 26-fold for C-SPIKES and MLSpike. OASIS output is scale-free and is not shown. In the insets, the count ratio is the inferred count divided by the true count (e.g. 4 inferred / 3 true); the range is the maximum ÷ minimum of that ratio across the noise ladder; the typical miscount is the fold distance from 1×, so under- and over-counting by the same factor score equally.

**Extended Data Fig. 9.**
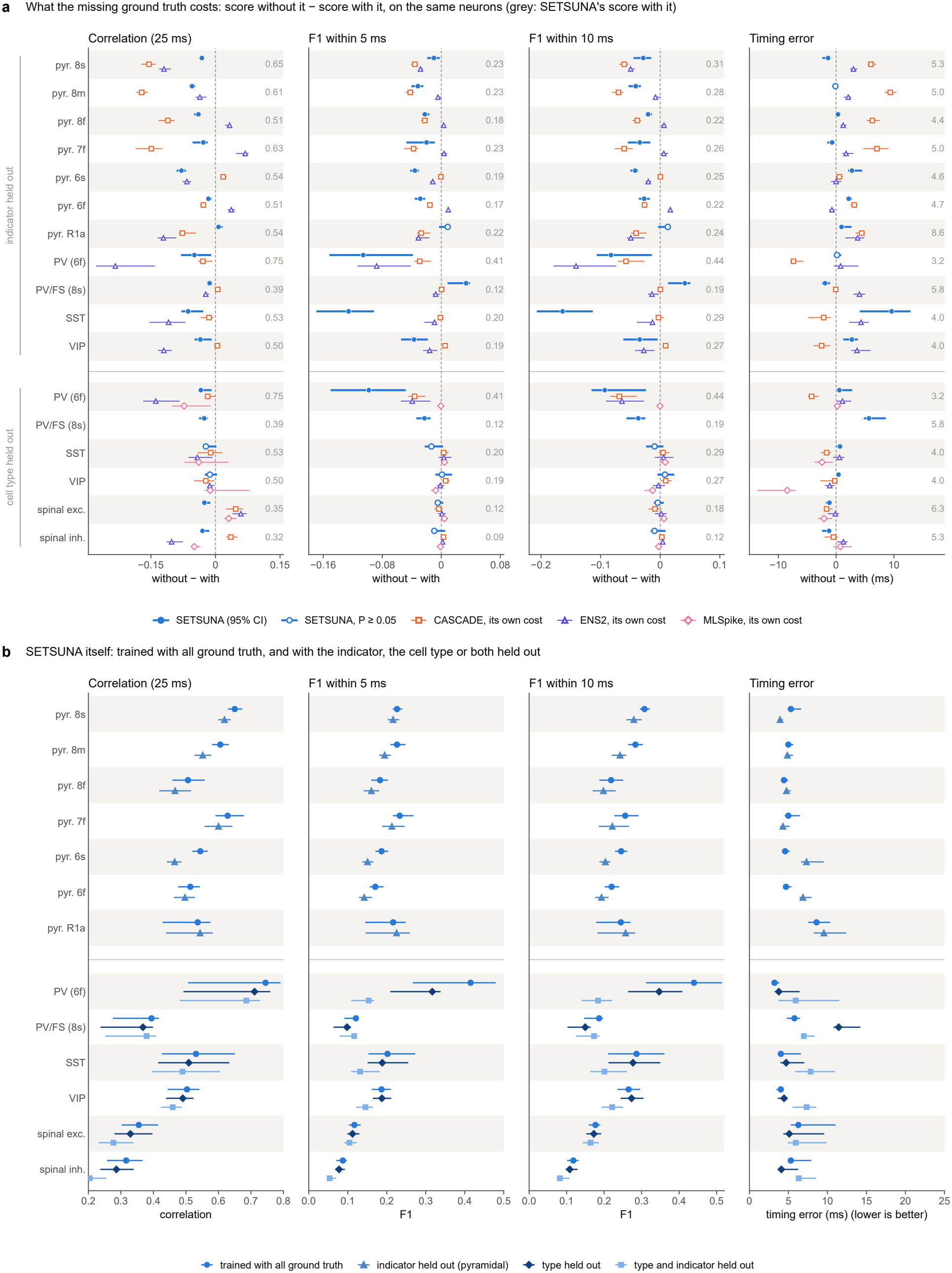
What missing ground truth costs SETSUNA and the published methods. **a**, With the indicator or the cell type held out of training, the score without that ground truth minus the score with it, on the same neurons, for SETSUNA (blue; 95% confidence interval from a paired neuron bootstrap, 2,000 resamples within cross-validation folds) and for each published method (hollow markers, its best arm without ground truth minus its best arm with it); gray numbers, SETSUNA’s score with ground truth; correlation with a 25 ms kernel, F1 within 5 and 10 ms and timing error, means over 1–30 Hz and ν ≤ 30. Every SETSUNA interval that excludes zero has P ≤ 0.036 (two-sided bootstrap); open blue markers, P ≥ 0.05. **b**, SETSUNA’s own scores when trained with all ground truth, with the cell type held out and with the cell type and indicator held out (interneurons and spinal neurons), and with the indicator held out (pyramidal neurons) (means over 1–30 Hz and ν ≤ 30, as in (a); 95% neuron-bootstrap confidence intervals). The comparison of SETSUNA with each published method under each condition is in Fig. 6b.

**Extended Data Fig. 10.**
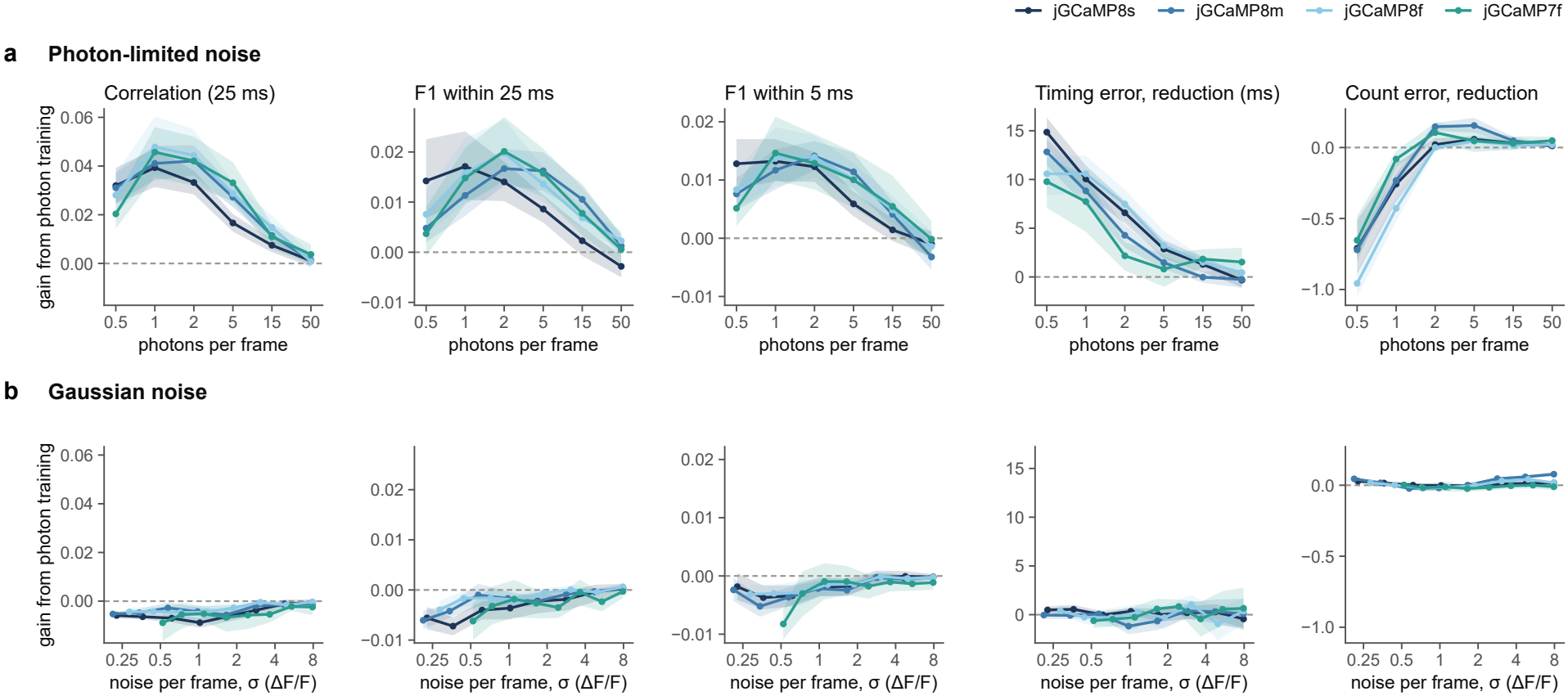
What training with photon noise gains and costs. SETSUNA as released minus the same model trained identically but with Gaussian noise only, scored on the same held-out neurons (jGCaMP8s, 39 neurons; jGCaMP8m, 42; jGCaMP8f, 36; jGCaMP7f, 22). Values above zero favor training with photon noise; for timing error and count error the gain is the reduction in error. Count error is the absolute log ratio of inferred to true spike count. Each point averages over frame rates from 1 to 30 Hz with equal weight per frame rate; shaded bands, 95% confidence intervals from a paired neuron bootstrap (2,000 resamples). Each metric shares its vertical axis across the two rows. **a**, Test traces with photon shot noise from a photomultiplier (Methods), by the mean number of detected photons per frame at baseline. **b**, Test traces with white Gaussian noise, by the noise level per frame σ, the standard deviation across frames of the noise in each frame’s ΔF/F sample. These are the eight levels of each indicator’s noise ladder (Methods), which have the same per-frame noise at every frame rate, so every point includes all frame rates; the lowest level is set by each indicator’s own recordings and so differs between indicators.

