## Supplemental Table for "Breaking the frame-rate limit of calcium imaging"


Ryoma Hattori


Supplementary Tables 1 and 2

**Supplementary Table 1 | Simultaneous imaging and electrophysiology used in this study.** Neurons, recordings and hours are those entering training and evaluation (recordings of at least 100 frames); hours are the imaged duration; native frame rates are from each recording's frame clock. Groups: pyramidal neurons of the seven evaluated indicators, used at both training stages; interneurons and spinal cord neurons of the evaluated populations, used by their model families; pyramidal neurons of six further indicators, used in the first, pooled stage and, by the model families that fine-tune on pooled indicators, also in the second; and interneurons recorded with indicators not evaluated here, used only by the interneuron models. Evaluation always held out the scored neurons (Methods; Extended Data Fig. 3). Zebrafish recordings of the CASCADE collection were not used. V1, primary visual cortex; S1, primary somatosensory cortex; CA3, hippocampal area CA3.

| Population | Indicator | Source | Region, preparation | Neurons | Recordings | Hours | Native rate (Hz) |
|---|---|---|---|---|---|---|---|
| **Pyramidal neurons: both stages, evaluated** | | | | | | | |
| Pyramidal | jGCaMP8s | GENIE[41] | V1, in vivo | 39 | 184 | 8.3 | 120.1–122 |
| Pyramidal | jGCaMP8m | GENIE[41] | V1, in vivo | 42 | 191 | 8.8 | 120.1–122 |
| Pyramidal | jGCaMP8f | GENIE[41] | V1, in vivo | 36 | 140 | 6.2 | 110.1–122 |
| Pyramidal | jGCaMP7f | GENIE[40] | V1, in vivo | 22 | 65 | 2.9 | 122–127.9 |
| Pyramidal | GCaMP6s | GENIE[42] | V1, in vivo | 7 | 18 | 1.2 | 60.1 |
| Pyramidal | GCaMP6s | Allen Institute[50] | V1, in vivo | 32 | 32 | 1.3 | 118.1–158.3 |
| Pyramidal | GCaMP6s | spikefinder[51] | V1, in vivo | 18 | 18 | 1.7 | 59.1 |
| Pyramidal | GCaMP6s | Wei et al.[52] | V1, in vivo | 22 | 45 | 2.4 | 55 |
| Pyramidal | GCaMP6f | GENIE[42] | V1, in vivo | 11 | 33 | 2.1 | 60.1 |
| Pyramidal | GCaMP6f | Allen Institute[50] | V1, in vivo | 48 | 48 | 2.4 | 158.3–179.9 |
| Pyramidal | GCaMP6f | Wei et al.[52] | V1, in vivo | 20 | 32 | 1.9 | 55.1–58.3 |
| Pyramidal | jRGECO1a | GENIE[49] | V1, in vivo | 11 | 27 | 2.0 | 29.6 |
| **Interneurons and spinal cord neurons: evaluated** | | | | | | | |
| PV | GCaMP6f | Khan et al.[53] | V1, slice | 13 | 41 | 3.6 | 26.6 |
| PV | GCaMP6f | CASCADE collection[29] | V1, in vivo | 4 | 4 | 0.5 | 30 |
| PV/FS | jGCaMP8s | Zhang et al.[41] | V1, in vivo | 9 | 44 | 2.0 | 122 |
| SST | GCaMP6f | Khan et al.[53] | V1, slice | 17 | 83 | 6.2 | 26.6 |
| VIP | GCaMP6f | Khan et al.[53] | V1, slice | 11 | 44 | 4.2 | 26.6 |
| Spinal excitatory | GCaMP6s | Rupprecht et al.[54] | spinal dorsal horn | 21 | 66 | 3.2 | 2.5–46.8 |
| Spinal inhibitory | GCaMP6s | Rupprecht et al.[54] | spinal dorsal horn | 23 | 65 | 3.4 | 2.5–54.6 |
| **Pyramidal neurons: first stage only, not evaluated** | | | | | | | |
| Pyramidal | OGB-1 | Theis et al.[31]; Kwan & Dan[55] | V1, in vivo | 37 | 68 | 4.4 | 7.8–15.6 |
| Pyramidal | Cal-520 | Tada et al.[56] | S1, in vivo | 8 | 161 | 0.4 | 500 |
| Pyramidal | GCaMP5k | Akerboom et al.[57] | V1, in vivo | 9 | 9 | 0.5 | 50 |
| Pyramidal | R-CaMP1.07 | Schoenfeld et al.[58]; Bethge et al.[59] | CA3 and S1, in vivo | 13 | 167 | 1.4 | 10–20 |
| Pyramidal | jRCaMP1a | Dana et al.[49] | V1, in vivo | 9 | 17 | 1.4 | 14.8 |
| Pyramidal | XCaMP-Gf | Zhang et al.[41] | V1, in vivo | 8 | 18 | 0.8 | 122 |
| **Interneurons: interneuron models only, not evaluated** | | | | | | | |
| PV | OGB-1 | Kwan & Dan[55] | V1, in vivo | 7 | 7 | 0.3 | 15.6 |
| SST | OGB-1 | Kwan & Dan[55] | V1, in vivo | 5 | 20 | 0.8 | 15.6 |
| Fast-spiking | jGCaMP7f | Zhang et al.[41] | V1, in vivo | 1 | 2 | 0.1 | 122 |
| Fast-spiking | jGCaMP8f | Zhang et al.[41] | V1, in vivo | 3 | 6 | 0.3 | 122 |
| Fast-spiking | jGCaMP8m | Zhang et al.[41] | V1, in vivo | 2 | 10 | 0.5 | 120.1 |

| | | | | | | | |
|---|---|---|---|---|---|---|---|
| Fast-spiking | XCaMP-Gf | Zhang et al.[41] | V1, in vivo | 2 | 7 | 0.3 | 120.1–122 |
| **Totals** | | | | | | | |
| Evaluated populations | | | | 406 | 1180 | 64.3 | |
| Training only | | | | 104 | 492 | 11.0 | |

**Supplementary Table 2 | Training frame rates.** Stage 1 trained each model family at 1, 3, 10, 15, 35 and 120 Hz. Stage 2 fine-tuned one model per indicator and frame-rate band at the rates listed (Hz), each reached by decimating the native recording at every sampling phase (Methods); each rate is realized as the native rate divided by an integer step, so achieved rates differ slightly from the nominal ones, and rates above a recording's native rate are not used. At deployment a recording is processed by the band whose training range contains its frame rate (the higher band where two overlap) or, in a gap between bands or beyond the highest, by the band with the nearest training rate on a logarithmic scale. jRGECO1a and GCaMP6f interneuron recordings were made at 26.6–30 Hz, so no HIGH band was trained for them; the SST and VIP models used one set of rates with the LOW and MID window lengths.

| Population | Indicator | LOW | MID | HIGH |
| --- | --- | --- | --- | --- |
| Pyramidal | jGCaMP8s | 1, 3, 6, 10 | 8, 10, 20, 35, 60 | 40, 60, 120 |
| Pyramidal | jGCaMP8m | 1, 3, 6, 10, 13 | 8, 10, 13, 20, 35, 60 | 40, 60, 120 |
| Pyramidal | jGCaMP8f | 1, 3, 6, 10, 13 | 8, 10, 13, 20, 35, 60 | 40, 60, 120 |
| Pyramidal | jGCaMP7f | 1, 3, 6, 10 | 8, 10, 20, 40, 60 | 40, 60, 120 |
| Pyramidal | GCaMP6s | 1, 2, 3 | 3, 6, 10, 20, 35 | 40, 60, 90, 120 |
| Pyramidal | GCaMP6f | 1, 2, 4, 6, 8 | 8, 15, 25, 50 | 40, 60, 90, 120 |
| Pyramidal | jRGECO1a | 1, 2, 4, 6, 8 | 8, 15, 25 | — |
| PV | GCaMP6f | 1, 2, 4, 6, 8 | 8, 15, 25, 50 | — |
| PV/FS | jGCaMP8s | 1, 3, 6, 10 | 8, 10, 20, 35, 60 | 40, 60, 120 |
| SST, VIP | GCaMP6f | 1, 2, 5, 9, 13, 25 | 1, 2, 5, 9, 13, 25 | — |
| Spinal (excitatory, inhibitory) | GCaMP6s | 1, 2, 3 | 3, 6, 10, 20, 35 | 40, 55, 90, 120 |
